# Modeling neural plate border differentiation using a *Xenopus* organoid system

**DOI:** 10.64898/2026.12.08.772346

**Authors:** Paul B. Huber, Cole T. Milas, Elizabeth N. Schock

## Abstract

The *Xenopus* animal cap system is a powerful tool for studying vertebrate stem cell lineage specification. Recently, this system has been used to pharmacologically induce animal caps into neural crest (NC) cells that differentiate into chondrocytes, melanoblasts, and cranial ganglia when grafted into host embryos. However, it remains unclear whether these cells possess intrinsic differentiation potential or require an inductive environment. Here, through transcriptome analysis of pharmacologically induced NC explants cultured *ex vivo*, we demonstrate that these explants form NC-derived cell types, including chondrocytes, melanoblasts, and cranial ganglia while also expressing markers for cranial sensory placodes, hatching gland, and cement gland, suggesting these explants have broader potential. *In situ* hybridization chain reaction analysis further reveals that chondrocyte, otic placode, and cement gland cells self-organize into complex structures resembling those observed in embryos. Overall, our findings demonstrate that animal cap-derived NPB cells can differentiate and self-organize *ex vivo*, establishing a bona fide organoid system for studying cell differentiation and tissue organization.

**Summary Statement:** The *Xenopus* animal cap assay has historically been used to define the signals and genes that are necessary and sufficient to specify a cell type. Here, we demonstrate that neural plate border induced animal caps differentiate and self-organize into neural crest, cranial sensory placode, hatching gland, and cement gland cell types.

## Introduction

The animal cap assay in *Xenopus* has been used for decades as a tool to understand gene function, lineage specification, and terminal differentiation of vertebrate stem cells (Asashima et al., 1990; Nieuwkoop, 1969; Slack et al., 1987). At the blastula stage of development, the animal pole of the embryo contains a transient population of pluripotent cells that can give rise to any part of the body plan (Nieuwkoop and Ubbels, 1972). During this time these cells (animal caps) can be excised through microsurgery, cultured in simple saline solution, and when given the proper instructional cues can adopt the fates of precursors for any lineage of the primary germ layers (Ariizumi and Asashima, 2001; Johnson et al., 2022; Kuroda et al., 2005). Compared to human induced pluripotent stem cells (iPSCs), the *Xenopus* animal cap system is remarkably fast and robust, with caps reaching high densities of induced cells in just days rather than weeks, and without the need for expensive, growth factor-enriched media (Yang et al., 2023). These advantages make this assay uniquely suited for implementing and evaluating new methods for understanding organ and tissue differentiation in a controlled environment outside of a living embryo.

Beyond making basic precursor cell fate decisions at the earliest stages of development, some manipulated animal caps have been shown to self-organize into complex, three-dimensional structures known as “organoids” (Angerilli et al., 2018; Lee et al., 2023). Pronephric tubule structures that are histologically similar to those observed in *Xenopus* larvae have been observed in activin A and retinoic acid treated animal caps (Uochi and Asashima, 1996). Cardiac cells with organized myofibrils that beat when cultured *ex vivo* have been generated via treatment of animal caps with high levels of activin (Ariizumi et al., 2003). Similar examples of complex organization or rudimentary function have also been observed for pancreatic tissue, notochord, and spinal cord made using *Xenopus* animal caps (Moriya et al., 2000; Moriya et al., 1998). These examples demonstrate that *Xenopus* organoids can be generated for a variety of cell types using excised animal cap cells.

The neural crest (NC) is a pluripotent embryonic cell population that is known for its ability to differentiate into a variety of cell types including bone/cartilage, melanocytes, and components of the peripheral nervous system (Collazo et al., 1993; Le Douarin and Dupin, 1993; Simoes-Costa and Bronner, 2015). These cells arise from a region of the ectoderm called the neural plate border (NPB) and are specified by gene regulatory networks which are driven by bone morphogenetic protein (BMP), Wnt, and fibroblast growth factor (FGF) signaling (Garcia-Castro et al., 2002; Garnett et al., 2012; Groves and LaBonne, 2014; Linker and Stern, 2004; Monsoro-Burq et al., 2005; Pla and Monsoro-Burq, 2018; Stuhlmiller and Garcia-Castro, 2012; Thawani and Groves, 2020). The NPB also gives rise to cranial sensory placodes, hatching gland, and cement gland in *Xenopus* embryos and these are likewise specified by Wnt, BMP, and/or FGF signaling (Ahrens and Schlosser, 2005; Brugmann et al., 2004; Drysdale and Elinson, 1991; Hong and Saint-Jeannet, 2007; McGrew et al., 1999; Wardle and Sive, 2003). Previous work in *Xenopus* has demonstrated that NC cells can be induced in animal caps via injection of *wnt8a* and *chordin* mRNA, *fgf4* and *chordin* mRNA, *wnt8a* and *snai2* mRNA, or dexamethasone-inducible *pax3* and *zic1* (Pax3-GR, Zic1-GR) mRNA (Hong and Saint-Jeannet, 2007; LaBonne and Bronner-Fraser, 1998). More recently, pharmacological modulation of Wnt and BMP pathways through addition of CHIR99021 (CHIR) and K02288 (herein referred to as BMPi) has also been sufficient to induce NC formation in animal caps (Huber and LaBonne, 2024). These pharmacologically induced NC explants have the same transcriptional profile as NC dissected from embryos and can form chondrocytes, melanocytes, and peripheral neurons when grafted back into embryos (Huber and LaBonne, 2024). These experiments demonstrated the competency of NC explants to differentiate within an inductive environment; however, it is unknown whether NC explants display organoid properties and can differentiate and self-organize when cultured *ex vivo*.

In this study, we utilize the previously established pharmacological induction model (+CHIR/BMPi) to generate NC explants from *Xenopus* animal caps and assess whether they have properties of organoids, being able to differentiate and self-organize *ex vivo*. Through time-course transcriptome analysis, we find that marker genes for chondrocytes, melanoblasts, and cranial ganglia are all expressed and their expression profiles follow the same temporal expression trajectory as observed in whole embryos. We further validate this finding using *in situ* hybridization chain reaction (HCR) and observe that NC derivatives can self-organize with chondrocytes, forming masses deep within the tissue, while melanoblasts remain superficial. Additionally, our transcriptome analysis revealed the expression of marker genes for other NPB-derived cell types (cranial sensory placodes, hatching gland, cement gland) with some of these cell types also possessing the ability to self-organize. Finally, we use our transcriptome data to identify potential novel genes involved in the differentiation of NPB-derived cell types. Through CRISPR-Cas9-mediated gene knockout, we identify *ttyh1* as a novel regulator of craniofacial development with important roles in facial skeleton, brain, and eye development. Taken together, our data suggest that CHIR/BMPi treated animal caps are *bona fide* NPB organoids that possess the ability to differentiate and self-organize.

## Results

### Markers for neural crest derivatives are expressed at different developmental timepoints in Xenopus tropicalis embryos

Before beginning to assess whether NC induced *Xenopus* explants express markers for NC-derived cell types when cultured *ex vivo*, we first sought to characterize the temporal expression of these markers in whole embryos. To do so, we performed HCR across multiple developmental stages corresponding to key shifts in NC cell development. First, we examined *sox9* and *col2a1* expression, which are markers for chondrocytes (Fig. 1A)(Bell et al., 1997; Bi et al., 1999; Healy et al., 1996; Lefebvre et al., 1997; Mori-Akiyama et al., 2003; Ovchinnikov et al., 2000; Zhao et al., 1997). As expected, *sox9* is expressed in pre-migratory NC cells (Fig. 1A,1) and continues to be expressed in a subpopulation of migratory NC cells, the otic vesicle, and the retina/periocular mesenchyme at stages 21, 24, and 28 (Fig. 1A, 2-4)(Spokony et al., 2002). At stage 28, *sox9* expression is observed in the branchial arches and likely marks early chondrogenic cells (Fig. 1A, 4). *Sox9* expression persists in the facial cartilages at stage 37 (Fig. 1A, 5). *Col2a1* expression was detected in the notochord beginning at stage 17 and persists through stage 37 (Fig. 1A, 6-10). We did not detect significant *col2a1* expression in the facial mesenchyme until stage 37, where it robustly marked the facial cartilages (Fig. 1A, 10). Additionally, both *col2a1* and *sox9* expression are observed surrounding the otic vesicle at stage 37 (Fig. 1A, 5,10).

**Figure 1.**
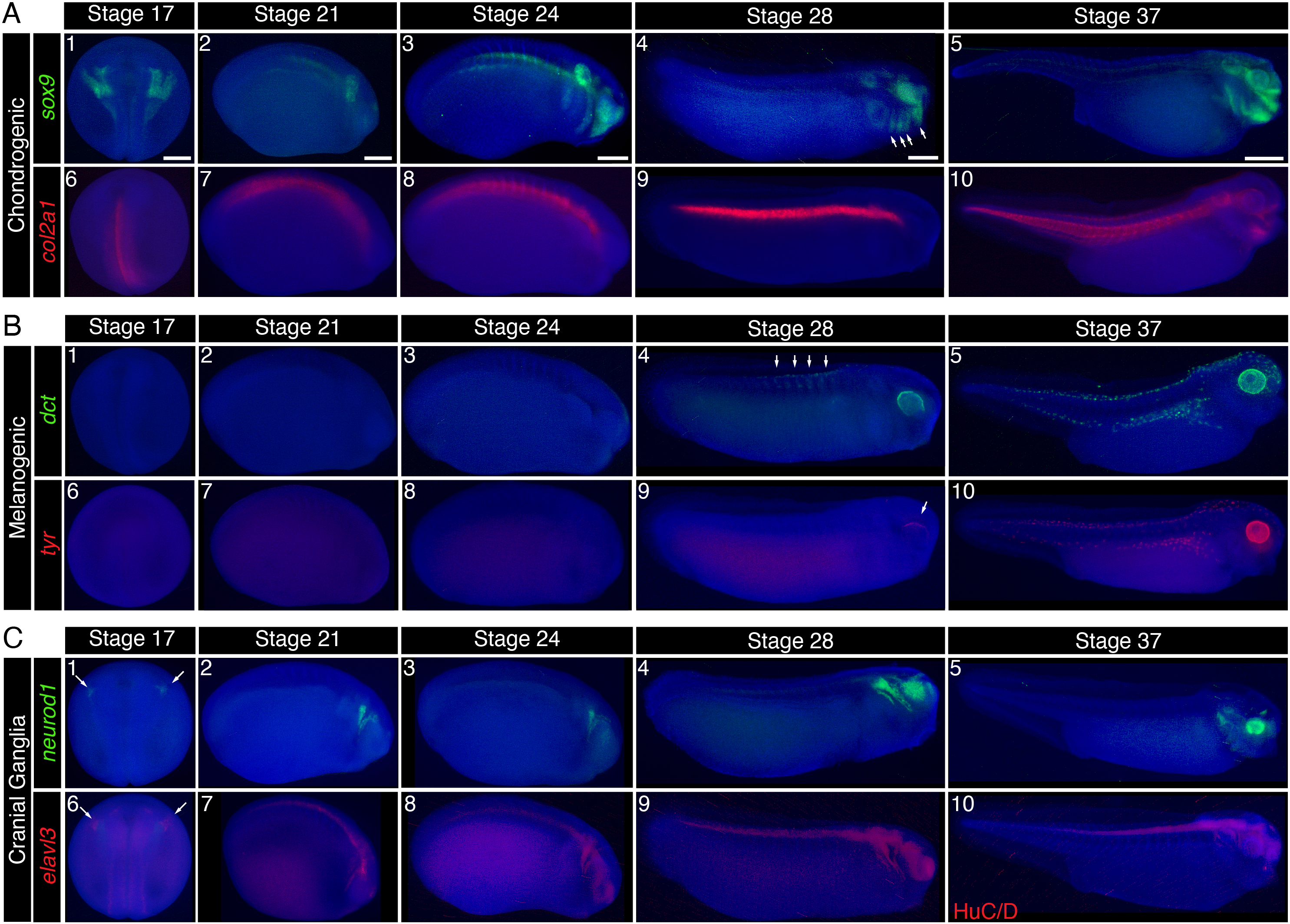
Temporal expression of neural crest derivative markers in *Xenopus tropicalis* embryos. Whole embryos across multiple developmental stages (17, 21, 24, 28, and 37) probed with HCR oligos for (A) chondrogenic markers *sox9* and *col2a1*, (B) melanogenic markers *dct* and *tyr*, and (C) cranial ganglia markers *neurod1* and *elavl3*. (C,10) Immunostaining for HuC/D in a stage 37 whole embryo. Arrows in (A, 4) indicate regions of early NC chondrogenesis. Arrows in (B,4) point to clusters of *dct*-positive cells and arrow in (B,9) points to *tyr*-positive cells in the retinal pigment epithelium of the eye. Arrows in (C1,6) indicate expression domains in the anterior placodal ectoderm. For all images, DAPI is shown in blue. Scale bars = 500 µm

For the melanogenic lineage, we examined expression of *dct* and *tyr* which encode for melanosomal enzymes and are definitive markers for commitment to the melanocyte lineage (Fig. 1B) (Jiao et al., 2004; Ludwig et al., 2004; Murisier et al., 2006, 2007). We first detected expression of *dct* in stage 28 embryos around the eye and in cells along the dorsal axis of the embryo, posterior to the otic vesicle (Fig. 1B, 4). *Tyr* expression was only detected around the eye at stage 28 (Fig. 1B, 9). By stage 37, both *dct* and *tyr* expression was observed in many dorsal cells along the anterior to posterior axis and further ventrally. Both *dct* and *tyr* were robustly expressed in retinal tissue at stage 37 (Fig. 1B, 5,10). Finally, we examined the expression of *elavl3,* which encodes the HuC protein which is a pan-neuronal marker expressed in cranial nerves and ganglia, and *neurod1,* which marks the neurogenic population of NCs that give rise to the cranial ganglia (Lee et al., 1995; Marusich and Weston, 1992; Schlosser and Northcutt, 2000; Wakamatsu and Weston, 1997). Both were expressed bilaterally at stage 17 in regions corresponding with neurogenic placodes (Fig. 1C, 1,6). Both *neurod1* and *elavl3* continue to be expressed in cranial ganglia, which are derived from both NC and placode, through stage 28 (Fig. 1C, 1-4, 6-9). At stage 37, *elavl3* mRNA expression was not observed in the cranial ganglia (Sup. Fig. 1); however, protein was readily present and marked parts of the central nervous system and the cranial ganglia (Fig. 1C, 10). *Neurod1* expression was detected in the cranial ganglia, eye, and otic vesicle at stage 37 (Fig. 1C, 5). Through these analyses, we establish temporal expression profiles in *Xenopus tropicalis* for genes associated with NC cell differentiation.

### Time course transcriptome analysis of CHIR/BMPi treated explants reveals expression of marker genes for neural crest derivatives, cranial sensory placodes, and hatching gland

It has previously been shown that NC induced explants can contribute to multiple NC derivatives (melanoblasts, chondrocytes, and peripheral neurons) when transplanted back into a host embryo prior to NC migration (Huber and LaBonne, 2024). We sought to determine if these explants could differentiate and self-organize into these cell types without environmental signals from a host embryo. To examine this, we dissected animal pole cells from stage 9 embryos and left them untreated or treated with CHIR and BMPi (referred to as CHIR/BMPi treated explants) until stage 17 to induce NC formation. At stage 17, CHIR/BMPi treated explants were moved to 1x MMR and allowed to further develop. Untreated explants, which become epidermis (Grunz and Tacke, 1989), were used as a control and cultured in 1x MMR for the whole time-course. Untreated and CHIR/BMPi treated explants were collected at stage 17, 21, 24, 28, and 37, as determined by sibling whole embryos, for RNA-seq (Fig. 2A). Induction of NC identity in CHIR/BMPi treated explants was validated by *foxd3 in situ* at stage 17 (Sup. Fig. 2) and only batches with robust *foxd3* expression were used for sequencing. While untreated and CHIR/BMPi treated explants were morphologically similar at stage 17, there were pronounced differences in the morphology of explants at later stages (Fig. 2B). We noticed the presence of a distinct patch of darker cells on CHIR/BMPi treated explants (Fig. 2B, 5 arrowheads) that persisted until stage 37 (Fig. 2B, 6 arrowheads). These were absent from untreated explants, which instead adopted a “bumpy” morphology and spun in the dish (Fig. 2B, 3), consistent with them becoming ciliated epidermal cells. Additionally, we noticed the presence of individual melanoblasts on the CHIR/BMPi treated explants at stage 37 (Fig. 2B, 6 arrows).

**Figure 2.**
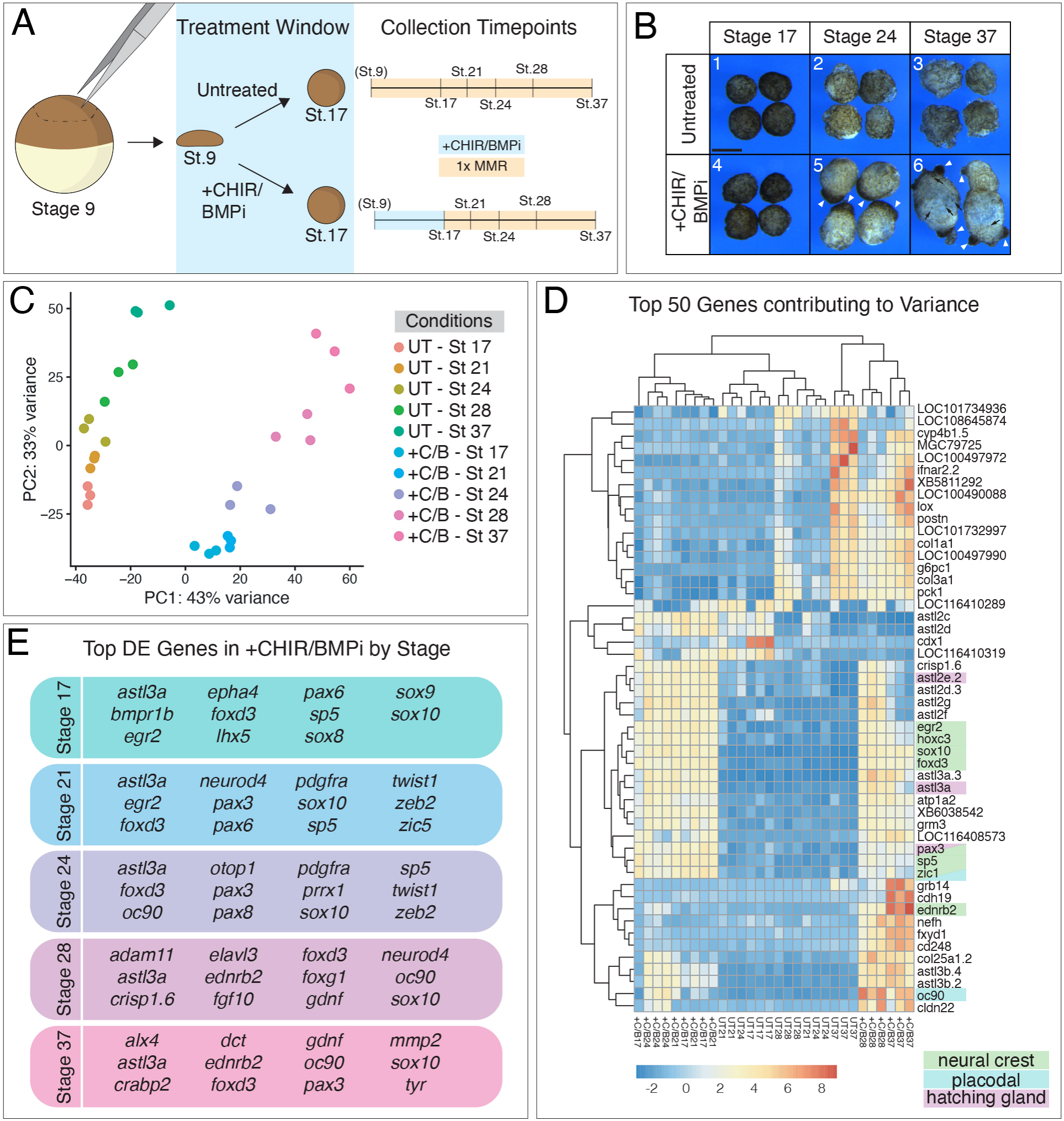
Transcriptome analysis of CHIR/BMPi treated explants reveals temporal signatures that parallel *in vivo* neural crest development. (A) Schematic of experimental design for time course RNA-seq experiments. The animal pole cells of wildtype stage 9 embryos were manually dissected, and explants were cultured in either 1x MMR (untreated) or +CHIR/BMPi until stage 17 where all explants were moved to 1x MMR. Explants were collected at stages 17, 21, 24, 28, and 37. (B) Brightfield images of untreated or CHIR/BMPi treated explants at stage 17, 24, and 37. White arrowheads point to patches of darker cells and black arrows point to individual melanoblasts. (C) PCA plot comparing variance between the transcriptomes of untreated and CHIR/BMPi treated explants. (D) Heatmap of the top 50 genes contributing to the variance between transcriptomes. Genes associated with neural crest (green), placodes (blue), or hatching gland (pink) are highlighted. (E) Lists of differentially expressed genes (p_adj_ < 0.05; L2FC > 2) between untreated and CHIR/BMPi treated explants at each assayed stage. Untreated (UT), CHIR/BMPi treated (+C/B)

When we compared the transcriptomes of untreated and CHIR/BMPi treated explants using Principal Component Analysis (PCA), we found that samples clustered into two separate groups (by condition) along PC1 (Fig. 2C). We found that both datasets were distributed across PC2, correlating with developmental time (Fig. 2C). When we examined a heatmap of the top 50 genes contributing to the variance among the samples (Fig. 2D), we identified several genes associated with NC or NPB cell identity (*foxd3*, *sox10*, *pax3*, *zic1*). We also noted that *ednrb2* was on the list, a well characterized melanoblast gene, suggesting that the CHIR/BMPi treated explants can differentiate into melanoblasts. When we examined the top differentially expressed genes (DEGs) between untreated and CHIR/BMPi treated explants at each timepoint (top 100 DEGs by log_2_ fold change and/or p_adj_; Sup. Table 1), we found that NC genes were among the top DEGs at all stages (Fig. 2E). At stage 17, CHIR/BMPi treated explants differentially expressed many NC markers (*foxd3, sox8, sox9, sox10, egr2, bmpr1b, epha4*). We also found that *twist1*, *zeb2*, and *pdgfra,* genes associated with NC migration, are differentially expressed in CHIR/BMPi treated explants at stages 21 and 24. At stages 28 and 37 many genes associated with NC cell differentiation, including *alx4*, *crabp2*, *dct*, *elavl3*, *ednrb2*, *gdnf*, *neurod1*, and *tyr,* were enriched in CHIR/BMPi treated explants. These transcriptome data indicate that CHIR/BMPi treated explants follow the same developmental trajectory as NCs in the embryo, including expression of migration and differentiation genes.

Upon further examination of our transcriptome data, we also found that CHIR/BMPi treated explants were enriched for genes associated with hatching gland (*astl3a*, *astl3a.3, crisp1.6*), the pre-placodal ectoderm (*lhx5*, *pax6*), and otic vesicle (*oc90, fgf10, otop1, pax8*) (Fig. 2D,E). These findings were intriguing and suggested that CHIR/BMPi treated explants may have a broader potential than we initially thought and form other NPB-derived cell types. Herein, we refer to CHIR/BMPi treated explants as NPB explants.

### Neural plate border explants form hatching and cement glands

We were intrigued by the observation that NPB explants expressed markers for hatching gland and cranial sensory placodes and wanted to further characterize the formation of non-NC cell types in our NPB explants. The hatching gland forms on the superficial layer of ectoderm that is medial to the NC (Hong and Saint-Jeannet, 2007). Several hatching gland genes are also expressed in the cement gland (Gawantka et al., 1998; Huber et al., 2001; Park et al., 2009) which are also thought to arise from the NPB (Wardle and Sive, 2003). We noticed the darker cells in NPB explants appeared similar to cement glands in (Fig. 2B, 5) and noted they adhered to forceps when touched. Before examining NPB explants for expression of marker genes for hatching and cement glands, we characterized the spatial and temporal expression of cement gland marker *ag1* and hatching gland marker *astl3a* to ensure expression of these specific genes was non-overlapping (Fig. 3A). We find that both genes are expressed in unique cell populations from stage 17 through stage 37 and are both highly specific markers for these cell types. Next, we generated heatmaps for known hatching gland and cement gland genes (Fig. 3B,C) and compared expression of marker genes at stage 17 and stage 37 to survey the establishment and maturation of these cell types. We find that many of these genes (*ag1*, *astl3a*, *pax3*, *crisp1*.*6*, *pitx1*, and *pitx2*) are highly enriched throughout the entire time course, while others become expressed at later stages (*plod2*, *cxcl14*) or are downregulated at later stages (*astl2c*, *klf17*) consistent with their reported expression in whole embryos (Jin and Weinstein, 2018; Park et al., 2009; Wardle and Sive, 2003).

**Figure 3.**
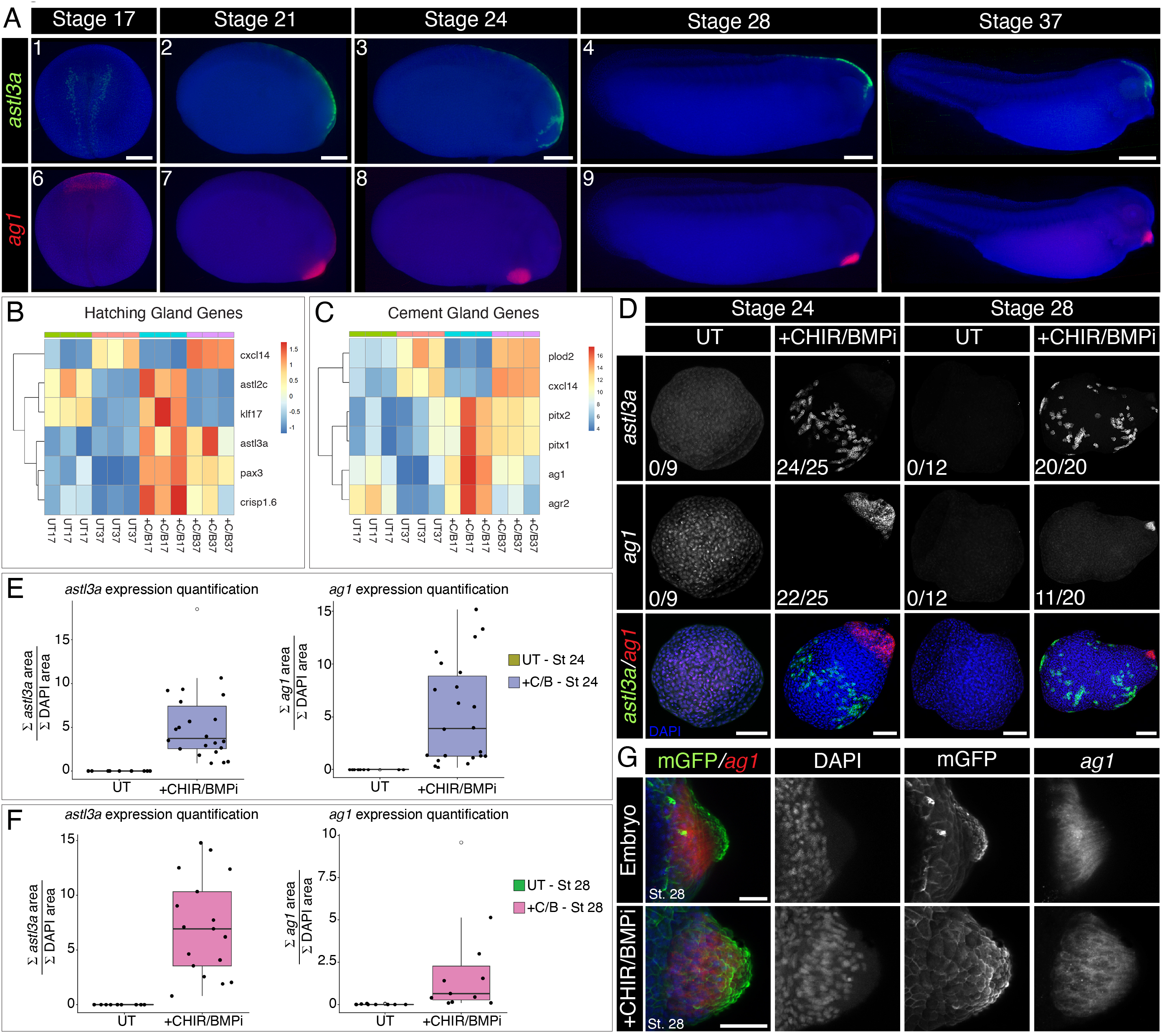
Neural plate border explants form hatching and cement glands. (A) Whole embryos across multiple developmental stages (17, 21, 24, 28, and 37) probed with HCR oligos for hatching gland marker *astl3a* (green) and cement gland marker *ag1* (red). (B) Heatmap of characterized hatching gland genes. (C) Heatmap of characterized cement gland genes. (D) Untreated and CHIR/BMPi treated explants probed with HCR oligos for *astl3a* and *ag1* at stage 24 and stage 28. (E,F) Quantification of *astl3a* and *ag1* expression area normalized over DAPI area in untreated and CHIR/BMPi treated explants at stage 24 and 28. Each dot represents an explant and statistical outliers (Tukey) are displayed as open dots. The median is shown on the graph. P-values comparing untreated to CHIR/BMPi treated explants are as follows: [*astl3a*; stage 24; p=3.8×10^-6^], [*astl3a*, stage 28; p=3.6×10^-6^], [*ag1*, stage 24; p=1.9×10^-5^], [*ag1*, stage 28; p=0.02]. (G) Immunofluorescent images for *ag1*, membrane GFP, and DAPI in stage 28 whole embryo and CHIR/BMPi treated explant. For all images, DAPI is shown in blue. Scale bars = (A) 500 µm, (D) 100 µm, (G) 50 µm; Untreated (UT), CHIR/BMPi treated (+C/B)

We next used HCR to examine expression of *astl3a* and *ag1* in untreated and NPB explants. In untreated explants, we did not detect any cells expressing *astl3a* at stage 24 or stage 28; *ag1* expression was faintly detected in cells at stage 24, but no expression was observed by stage 28 (Fig. 3D). In contrast, we find that expression of *astl3a* is heterogeneous in both stage 24 and stage 28 NPB explants and was expressed in individual or small clusters of cells throughout the explant (Fig. 3D). *Ag1* cells were frequently observed in clusters (stage 24-19/22; stage 28-7/11; Fig. 3D) and appeared morphologically similar to cement glands observed in whole embryos. Of the NPB explants examined, we found that *astl3a* expressing cells were present in 96% of NPB explants at stage 24 (n=24/25) and 100% at stage 28 (n=20/20), while *ag1* expressing cells occurred less frequently (n=22/25 at stage 24; n=11/20 at stage 28). We did not observe any cells expressing both *ag1* and *astl3a*, indicating these are two distinct populations within the NPB treated explants. Next, we sought to quantify the area of each explant expressing these markers, as normalized to the area of DAPI-positive cells, to determine how many cells within NPB explants had these identities and the extent of the observed variability between different explants (Fig. 3E,F). We found at stage 24 an average of 5.3% of the cellular area was *ag1* positive (n=22; p=1.9×10^-5^) with this decreasing to 2.0% at stage 28 (n=11; p=0.02). For *astl3a*, we found the average cellular area positive for *astl3a* was 5.2% (stage 24; n=22, p=3.8×10^-6^) and 7.1% (stage 28; n=17, p=3.5×10^-6^). Finally, we wanted to determine how the cellular organization of *ag1*-positive clusters compared to cement glands *in vivo*. We injected embryos with mRNA encoding membrane GFP and compared cement glands in embryos to *ag1-*positive regions in NPB explants. We found that the organization of *ag1*-positive regions in NPB explants was remarkably similar to cement glands *in vivo* (Fig. 3G). Both possessed a region without nuclei on the tip that was characterized by nodular smaller cells (whole embryo: n=5/5; NPB explant: n=6/6). Overall, these results indicate that NPB explants can form both hatching and cement gland cells. Furthermore, our HCR findings highlight the heterogeneity of the cells within the NPB explants, and the remarkable ability of *ag1* expressing cells to self-organize into cement gland-like structures.

### Neural plate border explants form otic vesicles, but not lens placodes

We next wanted to determine if cranial sensory placodes formed in NPB explants, as these should also be specified by attenuation of BMP and activation of Wnt signaling. First, we generated a heatmap for genes expressed in the pre-placodal ectoderm (PPE), focusing on expression of these genes at stages 17 in our dataset (Fig. 4A). We found that canonical placodal marker genes *six1* and *eya1* were robustly expressed in NPB explants compared to untreated explants (Schlosser, 2006). We additionally observed the expression of anterior PPE (*otx2, hesx1),* lateral PPE (*pax3*, *pax6*), and posterior PPE (*pax2*, *pax8*) genes (Schlosser, 2006). These data suggest that CHIR/BMPi treatment is sufficient to induce multiple axial levels of PPE.

**Figure 4.**
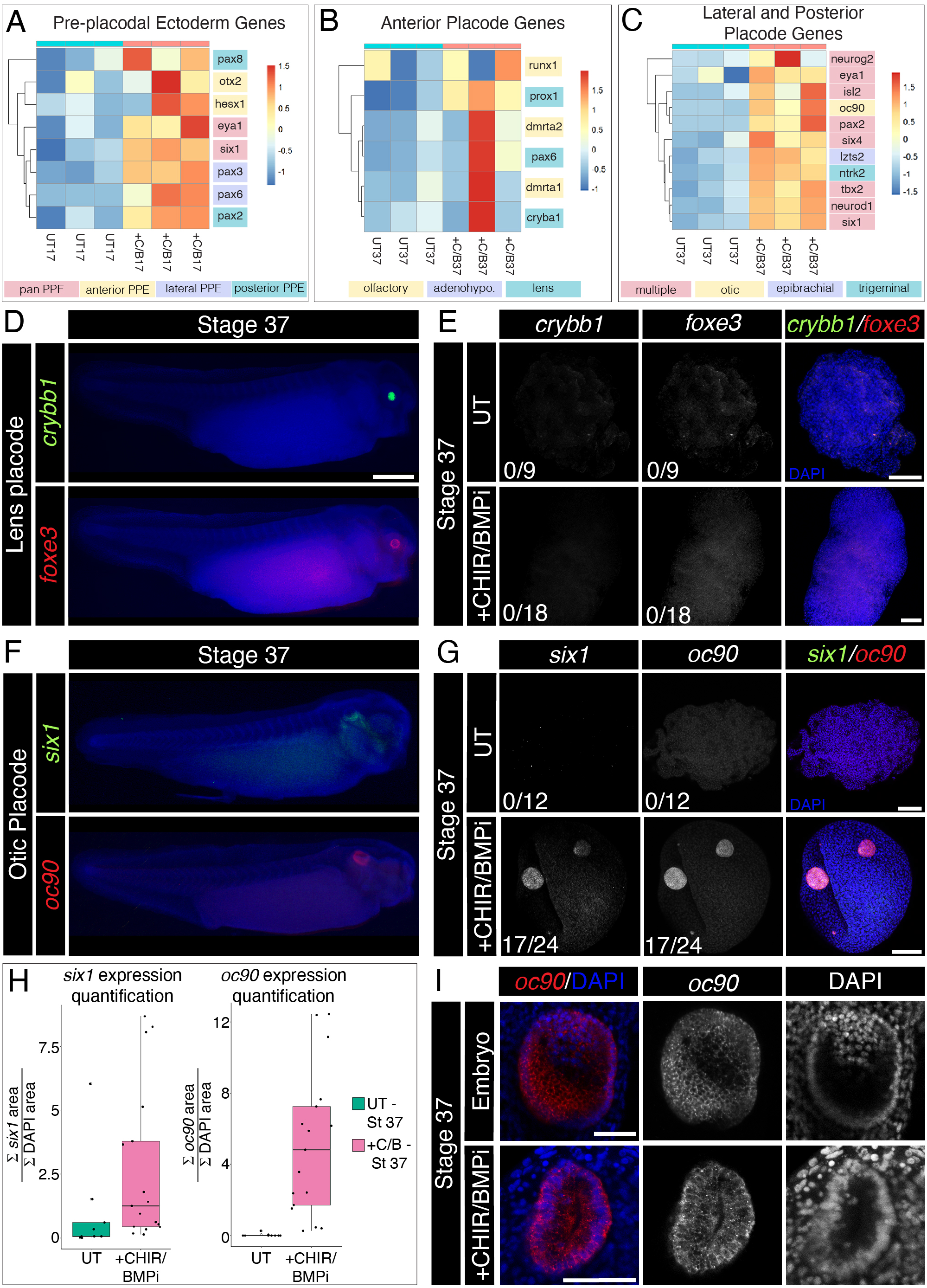
Neural plate border explants express pre-placodal ectoderm gene markers and form otic placodes but not lens placodes. (A) Heatmap of pre-placodal ectoderm (PPE) genes. (B) Heatmap of genes expressed in olfactory, adenohypophysis, and lens placodes. (C) Heatmap of genes expressed in otic, epibranchial, and trigeminal placodes. (D) Stage 37 whole embryos probed with HCR oligos for lens placode markers *crybb1* and *foxe3*. (E) Untreated and CHIR/BMPi treated explants probed with HCR oligos for *crybb1* and *foxe3* at stage 37. (F) Stage 37 whole embryos probed with HCR oligos for otic placode markers *six1* and *oc90*. (G) Untreated and CHIR/BMPi treated explants probed with HCR oligos for *six1* and *oc90* at stage 37. (H) Quantification of *six1* and *oc90* expression area normalized over DAPI area in untreated and CHIR/BMPi treated explants at stage 37. Each dot represents an explant, and statistical outliers are displayed as open dots. The median is shown on the graph. P-values comparing untreated to CHIR/BMPi treated explants are as follows: [*six1*; stage 37; p=0.047], [*oc90*, stage 37; p=5.1×10^-5^]. (I) Stage 37 whole embryo (otic vesicle region) or CHIR/BMPi treated explant probed with *oc90*. For all images, DAPI is shown in blue. Scale bars = (D, F) 500 µm, (E, G) 100 µm, (I) 50 µm; Untreated (UT), CHIR/BMPi treated (+C/B)

Next, we wanted to determine if the different types of cranial sensory placodes were able to differentiate in NPB explants. To assess this, we generated heatmaps examining the expression of specific marker genes, including those indicative of terminal differentiation, in stage 37 explants. We first wanted to determine if any anterior placodes (olfactory, adenohypophyseal, and lens) formed. We did not observe any gene expression for canonical adenohypophyseal genes (*pomc*, *hesx1*, *foxe1*) in either untreated or NPB explants (Sup. Fig. 4) (El-Hodiri et al., 2005). When we surveyed gene expression of olfactory (*runx1*, *dmrta1*, *dmrta2*) and lens (*pax6*, *cryba1*, *prox1*) placodes, we found that most of these markers were enriched in a single NPB explant replicate (Fig. 4B) (Altmann et al., 1997; Day and Beck, 2011; Huang et al., 2005; Park et al., 2009; Park and Saint-Jeannet, 2010; Parlier et al., 2013). These findings suggest that it may be possible for these cranial sensory placodes to differentiate, but it does not occur robustly in our system. Finally, we examined the temporal expression of marker genes for cranial sensory placodes derived from the lateral and posterior PPE (otic, epibranchial, trigeminal) at stage 37. Several PPE genes (*eya1*, *six1*, *six4, pax2, tbx2*) continue to be expressed at later developmental stages and in several cranial sensory placodes derived from the lateral and posterior PPE (Heller and Brandli, 1997; Riddiford and Schlosser, 2016; Schlosser, 2006; Schlosser and Ahrens, 2004; Schlosser et al., 2008; Square et al., 2015; Willardsen et al., 2014). We surveyed the expression of these genes as well as genes with specific expression in the otic (*oc90*), epibranchial (*lzts2*), and trigeminal (*ntrk2*) placodes (Chung et al., 2014; Desiderio et al., 2019; Gessert et al., 2011). We find that this cohort of genes are upregulated in NPB explants compared to untreated controls (Fig. 4C). While the broad expression of many of these genes across several cranial sensory placodes makes it challenging to draw definitive conclusions about which of these placodes form, these data suggest it is plausible that one or more of these sensory placodes form. Alternately, expression of these genes may indicate they have failed to mature. Overall, our data indicate that while all axial levels of PPE appear to be specified in early NPB explants, our expression analysis indicates that the cranial sensory placodes derived from the lateral and posterior regions may mature and differentiate.

To more definitively determine if NPB explants formed cranial sensory placodes and to what extent, we used HCR to assay marker gene expression in untreated and NPB explants. We decided to focus on the lens and otic placodes as our heatmap analysis suggested that some marker genes for these placodes were expressed and both placodes form distinct structures within the embryo, allowing us to assess any potential for self-organization. We first verified the specificity of our HCR probes in whole embryos using *foxe3 and crybb1* as markers for lens placode and *six1* and *oc90* as markers for otic placode (Fig. 4D,F) (Chung et al., 2014; Day and Beck, 2011; Ogino et al., 2008; Schlosser, 2006). When we probed for *foxe3 and crybb1* expression in stage 37 untreated and NPB explants, we found that these were not expressed in either condition (Fig. 4E). In contrast, when we probed for *six1* and *oc90* expression in stage 37 explants, we found that while these genes were not expressed in untreated explants, NPB explants displayed co-expression of these genes in oval shaped clusters of cells (n=15/24) highly reminiscent of otic vesicles (Fig. 4G). Of the explants examined, we found that of NPB explants, 70% expressed *six1* and *oc90* (n=17/24). When we quantified the area of each explant expressing these markers, we observed an average of 5.1% of the cellular area was *oc90* positive (n=17; p=5.1×10^-5^) and 2.7% was *six1* positive (n=17; p=0.047; Fig. 4H). Finally, we compared the cellular organization of the *oc90*-postive cells in NPB explants to otic vesicles in embryos. In both whole embryo otic vesicles (n=5/5) and in *oc90*-positive regions of NPB explants (n=7/7), we observe a distinct ring of nuclei around the edge of the *oc90*-positive region demonstrating parallel cellular organization (Fig. 4I). As a whole, these data suggest that NPB explants can be specified to multiple axial levels of PPE and can differentiate, minimally, in otic placodes. Similar to the cement gland, otic placode cells have a remarkable ability to self-organize and form structures recapitulating what is observed in whole embryos.

### Neural plate border explants differentiate into chondrocytes, melanocytes, and cranial ganglia

Given that NPB treated explants were able to form hatching glands, cement glands, and some placodes, we next sought to assess if NC derivatives could also form and if they could also self-organize. We first assessed *hox* gene expression to determine what axial level of NC were being made. We observe expression of *hox* genes associated with cranial NC (*hox2*, *hoxa3*, *hoxb1*, *hoxb2*, *hoxc3*) (Parker et al., 2018), but not more posterior NC populations (Sup. Fig. 3). Given these appear to be cranial NC, we generated a heatmap for known markers of melanoblast, cranial ganglion, and chondrocytes (Fig. 5A). We found that markers for all these cell types were robustly expressed compared to untreated explants (Fig. 5A) and temporal expression trajectories for these genes followed what we observed in whole mount HCR staining (Fig. 5B; Fig. 1). When we probed for expression of *col2a1*, *dct*, and HuC/D in untreated and NPB explants, we observed all three markers were present in NPB explants (Fig. 5C). For *col2a1*-positive cells, we typically noted one of two expression patterns; expression was either scattered across cells in an almost “scale-like appearance” (n=8/17) or they formed spherical structures (n=9/17). *Dct* positive cells were found scattered throughout the explants (n=17/17) and HuC/D positive cells presented either as small patches of cells or individual cells, but did not seem to form distinct structures (Fig. 5C). When we quantified the explants positive for marker gene expression, we found that an average of 3.9% of the cellular area was *col2a1* positive (n=17; p=7.9×10^-5^), 3.4% was *dct* positive (n=17; p=4.7×10^-6^), and 2.9% was HuC/D positive (n=16; p=0.07; Fig. 5D).

**Figure 5.**
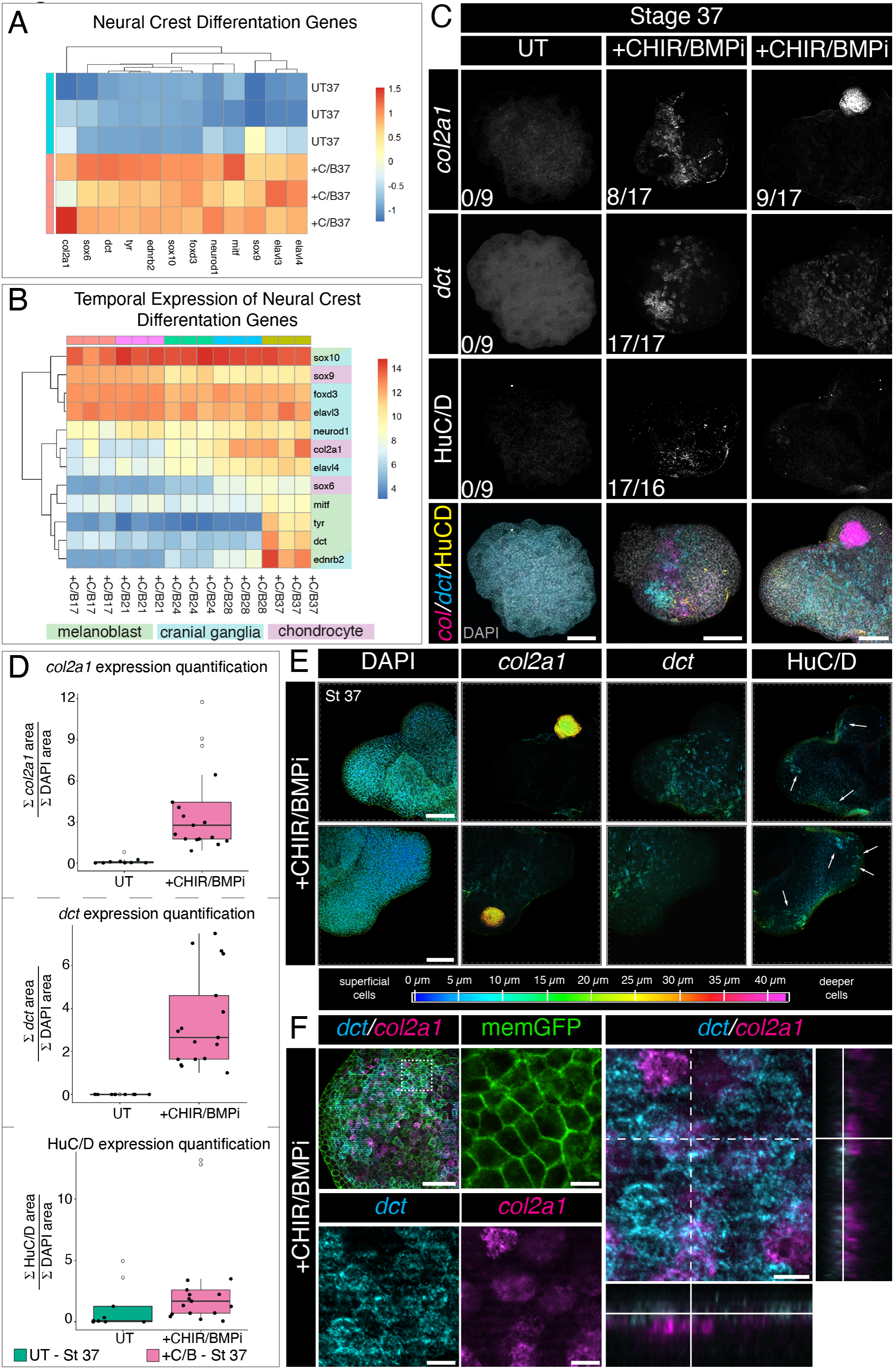
Neural plate border explants differentiate into chondrocytes, melanoblasts, and cranial ganglia. (A, B) Heatmaps of NC differentiation genes. (C) Untreated and CHIR/BMPi treated explants probed with HCR oligos for *col2a1* and *dct* and immunostained for HuC/D at stage 37. (D) Quantification of *col2a1*, *dct,* and HuC/D expression area normalized over DAPI area in untreated and CHIR/BMPi treated explants at stage 37. Each dot represents an explant, and statistical outliers are displayed as open dots. The median is shown on the graph. P-values comparing untreated to CHIR/BMPi treated explants are as follows: [*col2a1*; stage 37; p=7.9×10^-5^], [*dct*, stage 37; p=4.7×10^-6^], [HuC/D; stage 37; p=0.07]. (E) Z-depth coding of CHIR/BMPi treated explants at stage 37. Cells closer to the surface are on the blue end of the spectrum while cells that are deeper within the explant are on the pink end of the spectrum. (F) Co-localization analysis of a single plane within the Z-stack of CHIR/BMPi treated explants expressing membrane GFP (memGFP). Individual channels and orthogonal view of zoomed region. For all merged images, DAPI is shown in gray. Scale bars = (C, E) 100 µm, (F) 50 µm and 10 µm (zoom); Untreated (UT), CHIR/BMPi treated (+C/B)

We next wanted to assess the organization of these three cell types and determine whether any cells co-expressed markers for more than one derivative. To analyze spatial organization, we generated depth maps of 3D z-stacks of NPB explants. We found that *dct* positive cells predominantly were on the surface of explants, while masses of *col2a1* positive cells were deeper in the tissue. HuC/D positive cells were more frequently observed closer to the superficial layer of cells (Fig. 5E). This organization recapitulates cell organization in the embryo and suggests that these cells can self-organize despite being cultured outside an embryo. Next, we wanted to determine if any cells in the explants were dual-positive for NC marker genes, suggesting mixed identities, or if they appeared to have distinct identities. We examined NPB explants for cellular co-localization of *col2a1* and *dct* in single optical section from a z-stack in NPB explants expressing membrane GFP. While it initially appeared that there may be cells that expressed both *col2a1* and *dct* in some NPB explants, when we carefully examined sequential optical sections and orthogonal views (n= 11/11), we found these *dct* expressing cells to be distinct from *col2a1* expressing cells (Fig. 5F). Overall, these data indicate that NC cells specified in NPB explants can differentiate into multiple lineages *ex vivo* that possess similar organizational strategies as observed in embryos.

### Identification of novel genes associated with the differentiation of neural plate border-derived cell types

Given that NPB explants differentiated into multiple NPB-derived cell types, we next wanted to use our RNA-seq data to identify novel genes that may be involved in their differentiation. To do so, we first generated a heatmap with the top 50 genes contributing to the variance within the NPB explants only (Fig. 6A). Of the genes on the heatmap, 86% displayed an expression pattern consistent with being important for differentiation. Among these were genes with well characterized roles in NC (col2a1, dct, tyr, ednrb2), placode (oc90), or hatching/cement gland (cxcl14) differentiation. Next, we performed K-means analysis on the transcriptomes of untreated and NPB explants (Sup. Fig. 5) (Godichon-Baggioni et al., 2019; Rau and Maugis-Rabusseau, 2018). We identified Cluster 10 as having an expression pattern consistent with genes involved in NPB differentiation (Fig. 6B). When we surveyed the genes in this cluster (Sup. Table 2), we found many known regulators of NC differentiation including (*col2a1*, *dct*, *ednrb2*, *gdnf*, *tyr*). We manually curated a list of genes from Cluster 10 with little to no described roles in craniofacial development or differentiation of NPB-derived cell types (Sup. Table 3) and cross-referenced these genes with those that are differentially expressed in stage 37 NPB explants compared to untreated (Fig. 6C). We found that 9/10 genes within this list also had log2fold change values greater than 5, indicating strong upregulation in NPB explants. We selected five genes from this list (*LOC101731639, LOC101733991, ndrg4, pcdhga11, ttyh1*) and generated *in situ* probes for these genes to characterize expression in *Xenopus* embryos (Fig. 6D-H). We found that *LOC101731639* and *LOC101733991* both were expressed in the cement gland, with *LOC101731639* being restricted to the anterior portion of the cement gland (Fig. 6D,E). *Ndrg4* was expressed in cranial ganglia as well as in the heart (Fig. 6F), while *pcdhga11* was expressed in the otic vesicle, near the rostral portion of the tail, and in mesenchyme surrounding the kidney and lung bud (Fig. 6G). Finally, expression of *ttyh1* was detected in the regions around the otic vesicle, facial mesenchyme, heart, somites, posterior mesenchyme, and within the brain (Fig. 6H). These expression data demonstrate that we were able to successfully identify potential novel regulators of cell type specific differentiation or maturation.

**Figure 6.**
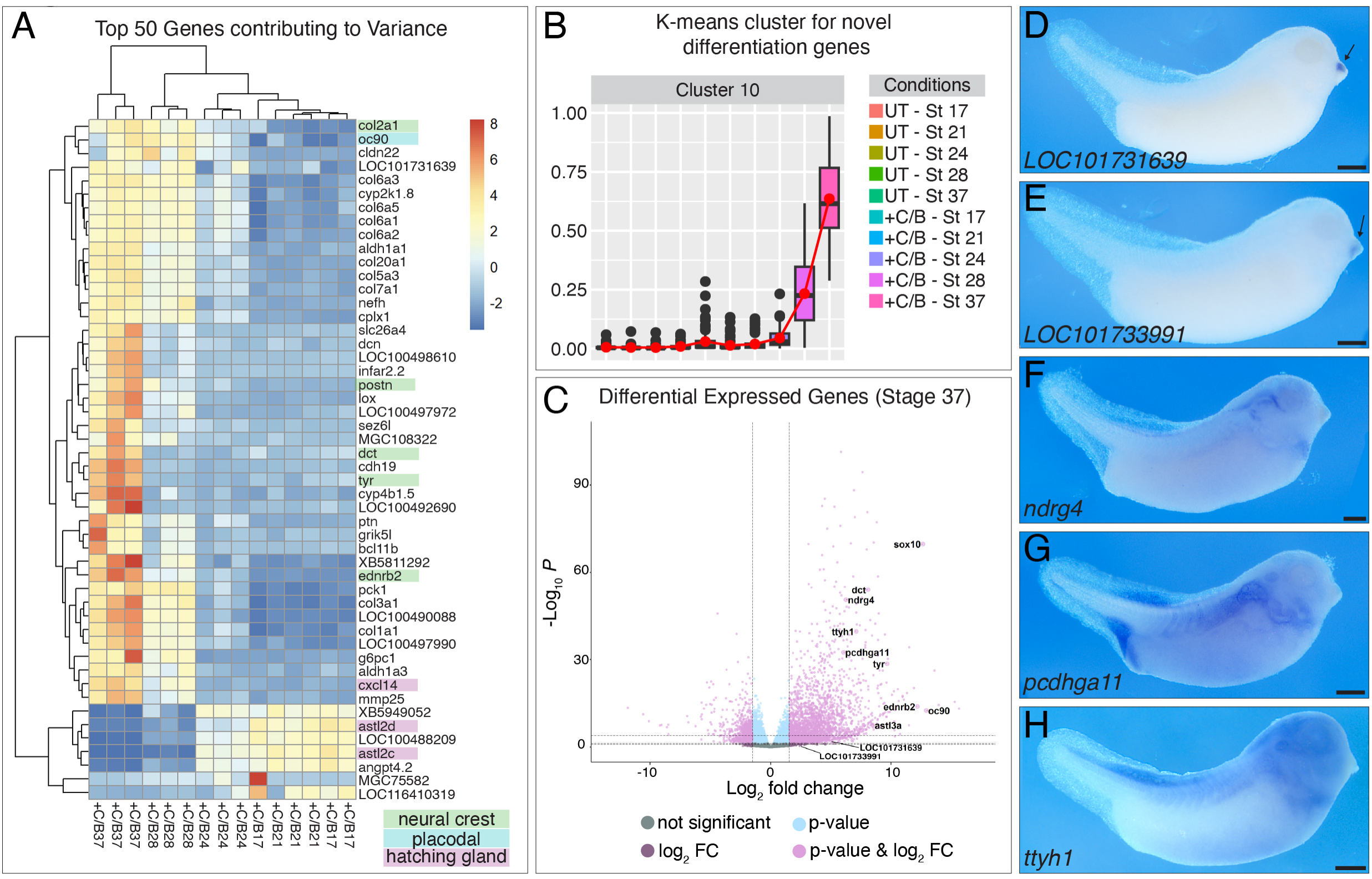
Identification of novel genes expressed in neural plate border-derived cell types. (A) Heatmap of the top 50 genes contributing to the variance between transcriptomes of CHIR/BMPi treated explants. Genes associated with neural crest (green), placodes (blue), or hatching gland (pink) are highlighted. (B) Cluster 10 from K-means analysis of transcriptomes of untreated and CHIR/BMPi treated explants. (C) Volcano plot of differentially expressed genes between stage 37 untreated and CHIR/BMPi treated explants. Genes upregulated in CHIR/BMPi treated are on the right, and individual data points of genes of interest are labeled. *In situ* hybridization on stage 37 whole embryos for (D) *LOC101731639*, (E) *LOC101733991*, (F) *ndrg4*, (G) *pcdhga11*, and (H) *ttyh1*. Arrows point to expression in the cement gland. Scale bars = (D-H) 500 µm; Untreated (UT), CHIR/BMPi treated (+C/B)

### CRISPR-Cas9-mediated knockout of ttyh1 results in severe craniofacial phenotypes

We next wanted to determine if any of these genes have a functional role in regulating the differentiation of a NPB-derived cell type. We selected *ttyh1* as a candidate gene to investigate due to its broad expression within the facial mesenchyme at stage 37. *Ttyh1* encodes a membrane-bound chloride channel and is known to play a role in neural stem cell proliferation (Halleran et al., 2015; Kim et al., 2018; Nalamalapu et al., 2021). We further characterized the spatial-temporal expression of *ttyh1* in *Xenopus* through *in situ* hybridization and found that expression begins in the embryo around stage 24, with expression detected in otic placode and lens (Sup. Fig. 6). We next generated two guide RNAs (gRNAs) targeted within exon 1 of *ttyh1* to induce knockout through generation of indels (Fig. 7A). *Xenopus* embryos were injected at the 1-cell stage with ribonucleoprotein (RNP) complex for the two gRNAs and Cas9. We validated that we achieved efficient genome editing in injected embryos (Fig. 7B) and used Inference of CRISPR Edits (ICE) analysis and determined editing efficiency scores were between 90-100 with knockout scores ranging between 62-100 in injected embryos (Sup. Fig. 7). When we cultured *ttyh1* knockout (KO) embryos to stage 41, we noticed a pronounced difference in head shape compared to uninjected controls (n=31/51), and frequently observed edema and misshaped eyes (Fig. 7C). Using HCR probes for *col2a1*, we assessed the craniofacial cartilage in *ttyh1* KOs and found that it was highly dysmorphic (n=20/45; Fig. 7D). We noticed a collapse of midline structures with the fusion of the ceratohyal. In severe cases, we observed a complete collapse of distal cartilage and into rod-like projections at the midline (Sup. Fig. 8). We also noticed the cartilage surrounding the otic vesicle appeared to be rounder. When we examined the expression of *oc90*, we found that the otic vesicle was also misshaped and appeared to be rounder, consistent with the change in cartilage (n=20/45; Fig. 7E). We also assessed the central and peripheral nervous system by HuC/D immunostaining and found that the cranial ganglia formed and seemed morphologically normal, but the fore- and midbrain of *ttyh1* KO embryos appeared smaller (n=20/45; Fig. 7E). When we quantified the width of the forebrain and midbrain in wildtype and *ttyh1* KO embryos, we found the raw measurements for these regions to be smaller in *ttyh1* KO embryos (Sup. Fig. 9), but when normalized to head width, these regions were proportionally larger than wildtype (Fig. 7F). Lastly, we examined the eye of *ttyh1* KO embryo for defects, as *ttyh1* is strongly expressed in these cells. We find that the retina, via DAPI staining, is significantly smaller and *crybb1* HCR staining revealed that the lens is also significantly smaller (Fig. 7G,H). These data indicate that *ttyh1* plays an important and previously unrecognized role in the development of craniofacial complex, specifically in regulation of chondrogenesis, neurogenesis, and eye development.

**Figure 7.**
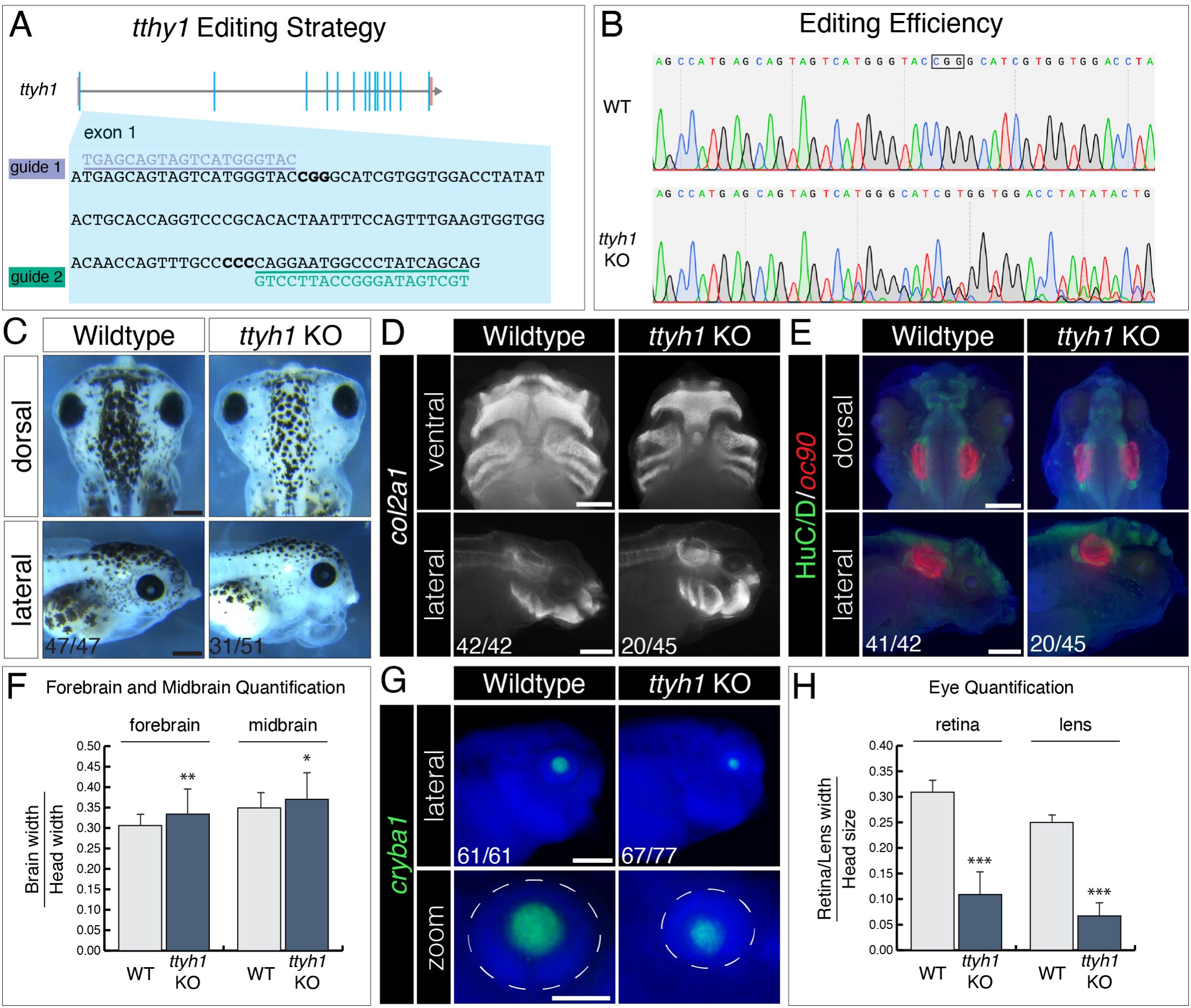
CRISPR-mediated knockout reveals novel role for *ttyh1* in craniofacial development. (A) Schematic of CRISPR editing strategy. Exons in *ttyh1* are blue boxes, the UTRs are salmon boxes, and the introns are gray lines. Guides are located within the first exon and are purple and green. PAM sites are bolded. (B) Chromatograms from wildtype (WT) and *ttyh1* knockout (*ttyh1* KO) embryos. The PAM site for guide 1 is in a black box in the WT sequence. (C) Dorsal and lateral brightfield images of stage 41 WT and *ttyh1* KO embryos. (D) Ventral and lateral images of WT and *ttyh1* KO embryos probed with HCR oligos for *col2a1*. (E) Dorsal and lateral images of WT and *ttyh1* KO embryos probed with HCR oligos for *oc90* (red) and immunostained for HuC/D (green). (F) Quantification of forebrain and midbrain widths, normalized to head width in WT (gray) and *ttyh1* KO (blue) embryos. Forebrain: p(**)=0.009; midbrain: p(*)=0.04. (G) Lateral images of WT and *ttyh1* KO embryos probed with HCR oligos for *crybb1.* (H) Quantification of retina and lens widths, normalized to head size in WT (gray) and *ttyh1* KO (blue) embryos. Retina: p(***)=1.9×10^-13^; lens: p(***)=1.5×10^-25^. Scale bars = (C-H) 500 µm, (G) 225 µm (lateral), 100 µm (zoom)

## Discussion

Organoids are derived from stem cells and can form small three-dimensional versions of tissues/organs that recapitulate the form and function of their *in vivo* equivalents. Self-organization and the ability of cells to differentiate are two defining features of organoids (Yang et al., 2023). Our results indicate that *Xenopus* NPB explants differentiate into a variety of cell types with the ability to self-organize when cultured *ex vivo*. Based on these findings, we conclude that these are *bona fide* NPB organoids. Through transcriptome and HCR analyses, we demonstrate that NC cells within NPB organoids can differentiate into chondrocytes, melanoblasts, and cranial ganglia and the temporal emergence of these cell types and their cellular organization mimics what is observed in embryos. We also demonstrate that hatching gland, cement gland, and some cranial sensory placodes can form in NPB organoids, with cement glands and otic placodes forming distinct organized structures. Overall, our work indicates that NPB organoids are an attractive system for understanding how NPB-derived cell types form and differentiate and can be a strong complementary model for work on these cell types in embryos.

### Comparing Xenopus NPB organoids to iPSC-derived neural crest organoids

In recent years, iPSC-derived NC organoids have emerged as tractable models for understanding mechanisms governing NC cell development and for modeling neurocristopathies. Several different protocols have been developed which rely upon modulation of Wnt, BMP and/or FGF signaling pathways and go through a NPB precursor state before generating NC (Kamiya et al., 2022; Moreno-Gonzalez et al., 2026; Motoike et al., 2025; Rockel et al., 2023; Seto et al., 2024; Taroc et al., 2025). NC cells within these organoids can migrate (Moreno-Gonzalez et al., 2026), and extended culturing of human NC organoids (∼1 month) resulted in the formation of chondrogenic masses and expression of marker genes for mandibular and maxillary mesenchyme (Seto et al., 2024). While these examples demonstrate there are protocols to develop NC organoids, these rely upon the continued supplementation of growth factors and take nearly a month for cells to differentiate.

Our *Xenopus* NPB organoid system provides a complementary system for generating NC cells and offers the advantages of being faster and more cost-effective. We observe organized, differentiated cell types in less than three days. Furthermore, we demonstrate that, once specified, cells within the NPB organoids do not require any exogenous growth factors for differentiation to occur. While we do not specifically assess if our NPB organoids have migratory abilities, we observe that NPB organoids cultured in the same well will fuse together at stages corresponding to *in vivo* NC migration and there is evidence of cadherin switching (*cdh1* to *cdh2*) in our transcriptomic data (Sup. Table 1). As we do not observe this in untreated control samples, we interpret these fusion events and cadherin switching to be signs of epithelial-to-mesenchymal transition (EMT) and potential subsequent migration between individual NPB organoids. Examining these properties is the focus of future work as is determining if we can bias the composition of NPB organoids towards specific fates by modulating signaling pathways with small molecules.

### Neural plate border specification and the resolution of four distinct cell types

The animal cap system has been used to generate NC cells and assess the requirement for specific genes for their formation for decades (Buitrago-Delgado et al., 2015; Buitrago-Delgado et al., 2018; Geary and LaBonne, 2018; Hong and Saint-Jeannet, 2007; Huber and LaBonne, 2024; Huber et al., 2024; LaBonne and Bronner-Fraser, 1998; Rao and LaBonne, 2018; Schock et al., 2023; York et al., 2023). Previous work has shown through mRNA titration of *noggin* and *wnt1* mRNA that specific levels of BMP and Wnt signaling are important determinants of which NPB cell type forms in animal cap experiments (Hong and Saint-Jeannet, 2007). Hatching gland marker expression was observed more strongly in the Wnt1 positive cells with higher BMP attenuation. In contrast, cement gland expression was strongest in Noggin only conditions, suggesting that Wnt activation may attenuate the formation of this cell type. Placode marker expression was more strongly induced in the absence of Wnt1 ligand, although still observed in Wnt1 positive conditions. In contrast, NC marker expression was only observed in *noggin* and *wnt1* injected animal caps (Hong and Saint-Jeannet, 2007). In our NPB organoid system, we observe a high degree of cellular heterogeneity with marker genes for NC, PPE, hatching and cement gland all being expressed at stage 17. Major unanswered questions of our study are how and when this cellular heterogeneity is achieved. While functionally pluripotent, the animal cap is not a uniform tissue; it consists of a pigmented superficial epithelial layer and an underlying mesenchymal layer (Green, 1999). As the dissected animal cap heals, large molecules become inaccessible to the inner layer (McDowell et al., 1997), making it likely that the concentration of CHIR/BMPi differs between the outer and inner cells of the NPB organoid. Additionally, dynamic and non-uniform expression of β-catenin and P-Smad1 and P-Smad2 among animal pole cells (Schohl and Fagotto, 2002) may lead to different interpretations of an instructive signal among individual cells. From our data, it is not possible to discern if there is differential patterning within the NPB organoids and how this may be occurring, but it is an exciting avenue for future studies.

### Intrinsic or paracrine programming of cell fates in NPB organoids

Previous work has demonstrated that NPB organoids grafted back into *Xenopus* embryos at stages prior to NC EMT can migrate and differentiate into chondrocytes, melanoblasts, and peripheral neurons (Huber and LaBonne, 2024). These experiments indicate that NC cells within the NPB organoids are competent to respond to inductive cues from the embryo. Here we show that once initially specified, NPB organoids have sufficient instructive information to differentiate without the addition of growth factors to the culture media. It has been reported that expression of some lineage specific markers occurs in NC cells prior to migration (Lencer et al., 2021; Lignell et al., 2017); however, that has not been observed in *Xenopus* (Kotov et al., 2024) and we do not see evidence for this in our transcriptome analysis. Given this, how are cells within NPB organoids instructed to differentiate? First, it may be that initial patterning of cells results in individual cells having epigenetic signatures that bias them towards a specific lineage at the point of specification, as observed in zebrafish trunk NC (Ling and Sauka-Spengler, 2019). As a lineage-specific chromatin blueprint may be already laid out, transcription factors are simply acting on regions of chromatin that are open to drive differentiation. Alternately, several growth factors have been implicated in the differentiation of distinct NC lineages, including BMPs for chondrocytes (Cela et al., 2016; Hu et al., 2008), and endothelins for melanoblasts (Larue et al., 2013; Shin et al., 1999). We did not examine expression of growth factors within our NPB organoid, but it could be that localized gradients form and are responsible for directing restricted patches of cells towards specific lineages. This may also help explain how self-organization occurs in NPB organoids.

### Novel gene discovery and use of NPB organoids for modeling neurocristopathies

Unbiased approaches, such as forward genetic screening and genome-wide association studies have led to the identification of many novel genes implicated in congenital diseases. Here, we use our time-course transcriptome analysis to identify potentially novel genes involved in differentiation of NPB-derived cell types. We focused our analysis on K-means Cluster 10, but other clusters such as Cluster 1 and 3 (Sup. Fig. 5) may contain additional novel genes involved in differentiation. A major outcome from this analysis was the identification of *ttyh1* as a novel regulator of craniofacial development. The tweety gene family is made up of three genes in vertebrates, *ttyh1*, *ttyh2*, and *ttyh3,* which encode for chloride channels (Nalamalapu et al., 2021). Homozygous *Ttyh1* knockout mice are born at normal Mendelian ratios and did not have any reported morphological differences, but a decrease in neurogenesis was observed in adult mice. The craniofacial complex was not examined in the mice, so it is possible that there are more subtle, non-lethal variations in the craniofacial skeleton that were not reported (Wu et al., 2019) or other tweety genes compensate for loss of *Ttyh1* in mammals. In *Xenopus*, we find that *ttyh1* is important for development of the facial skeleton, the eye, and the size of the brain. In the future, it would be interesting to examine earlier timepoints in development to determine how these phenotypes arise in *ttyh1* crispants as well as explore potential roles for other genes that came from our analyses.

In conclusion, we demonstrate that animal cap cells treated with CHIR/BMPi can be induced to form NPB organoids with cells within these organoids differentiating and self-organizing. We posit that *Xenopus* NPB organoids may be useful tools for studying neurocristopathies, especially when coupled with CRISPR-based genome editing strategies. Overall, NPB organoids are an excellent complementary system to existing NC organoid models that have the distinct advantages of being faster to generate and more cost-effective.

## Materials and Methods

### Embryological Methods

Wildtype *Xenopus tropicalis* embryos were staged and collected according to standard methods (Nieuwkoop and Faber, 1994). Embryos were cultured in 0.1x Marc’s Modified Ringer’s Solution (MMR) [0.1 M NaCl, 2 mM KCl, 1 mM MgSO_4_, 2 mM CaCl_2_, 5 mM HEPES (pH 7.8), 0.1 mM EDTA]. Animal cap explants were manually dissected during the late blastula stage and cultured in 1x MMR. Drug-treated explants [3 μM K02288 (VWR, TCK0065-10MG), 107 μM CHIR99021 (Sigma-Aldrich, SML1046-5MG)] were cultured at 22-28 °C from late stage 9 until stage 17. At stage 17, drug treated explants were transferred to 1x MMR, cultured, and then collected at indicated times. All explants were fixed in 1x MEM [100 mM MOPS (pH 7.4), 2 mM EDTA, 1 mM MgSO_4_] with 3.7% formaldehyde and dehydrated in methanol prior to *in situ* hybridization or HCR. Explants used for RNA extraction were frozen in Tri Reagent (Sigma, 93289-100ML) using liquid nitrogen prior to extraction. Results shown are representative of a minimum of three biological replicates.

### In situ hybridization chain reaction (HCR) and immunofluorescence

Our HCR protocol was modified slightly from the one described by (Choi et al., 2018). Briefly, whole embryos or explants were rehydrated, bleached, proteinase K treated (only select stages of whole embryos), fixed, then hybridized with DNA probe sets for *astl3a*, *ag1*, *oc90*, *dct*, *col2a1*, *sox9, six1*, *neurod1, elavl3, tyr, foxe3, or crybb1* and incubated overnight at 37°C. DNA probes for HCR were designed in Jupyter Notebook (Kuehn et al., 2022) and sequences can be found in (Sup. Table 4). Probe was removed and the samples were washed, followed by an overnight incubation in DNA hairpins labeled with Alexa 488, Alexa 546, or Alexa 647 (Molecular Instruments). Unbound hairpins were removed by washes with 5X SSCT (5X SSC with 0.1% Tween 20) before staining with DAPI (1:500; Fisher, EN62248).

Samples also undergoing immunostaining were moved to PBS after unbound hairpins were removed and then blocked in IF block solution (10% NGS with 0.1% Triton in PBS) for 1 hour. HuC/D primary antibody (1:100; Fisher, A21271) or GFP primary antibody (1:500; Fisher, A10262) was applied and samples were incubated at 4°C overnight. Unbound antibodies were removed through several 1X PBST washes. Samples were incubated with Alexa 488/546/647 secondary antibodies (1:500; Fisher, A11039, A21235, A21235) and DAPI at 4°C overnight. Secondary antibodies were removed through 1X PBST washes, after which samples were stored in PBS or mounted using Fluoromount G (Fisher, 50-187-88) until imaged.

### Imaging

A Leica M205 FA fluorescence stereo microscope (Leica Microsystems) was used to image whole embryos using BFP, GFP, RFP and CY5 filters. A Leica K8 camera was used to capture color and fluorescent images. For explants, a Nikon A1 confocal microscope (Nikon Corporation) was used to capture fluorescent images using 405, 488, 561 and 640 nm laser lines.

### Image analysis

NIS-Elements imaging software by Nikon was used for confocal image quantification. Expression was differentiated from background by an intensity threshold cut-off established for each set of images. DAPI channels were processed using the “clean” and “close holes” binary processing functions. The “clean” function was applied to Far-Red, TRITC, and FITC channels. The expression area of each z-slice was measured. Area measurements for each channel were summed for individual image files. The summed area for a given channel was normalized by the sum of the DAPI for the same image. Depth maps of 3D z-stacks were generated on NIS-Elements. Blending was set to depth coded alpha and LUTs were adjusted for image clarity. For assessing co-localization of HCR signals, max intensity projections of explants were generated and regions that appeared to have both *dct* and *col2a1* expressing cells were manually analyzed. Individual optical sections of z-slices and orthogonal views of z-stacks were examined at multiple regions within an explant to determine if any cells expressed both *col2a1* and *dct*. Membrane GFP was used as a guide to help determine cell boundaries for co-localization analysis.

### Image processing and figure construction

All raw image sequences were initially processed in Fiji and max intensity projections of z-stacks were generated. Max intensity projections or other image files were adjusted using Adobe Photoshop adjustment layers (Brightness/Contrast, Levels, Curves, Hue/Saturation). Images from the same experimental set were processed identically in Adobe Photoshop. All figures were constructed using Adobe Illustrator.

### RNA isolation, library prep, sequencing, and computational analyses

Total RNA was isolated from 10-15 animal caps using Tri Reagent with LiCl precipitation. Approximately 100-250 ng of RNA was used for preparation of libraries using NEBNext Poly(A) mRNA Magnetic Isolation Module (E7490L), NEBNext Ultra II directional RNA Library Prep Kit (N7760L), and the NEBNext multiplex oligos for Illumina (E7335S). Sequencing services were provided by GENEWIZ from Azenta Life Sciences (South Plainfield, NJ, USA). Paired reads were checked for quality using FastQC (Babraham Bioinformatics) and aligned to the *Xenopus tropicalis* genome v10.0 (Xenbase) using STAR aligner (Dobin et al., 2013). HTSeq count was used to count aligned reads (Putri et al., 2022). Rstudio was used for all differential expression and principal component analyses (using the DESeq2 package) with an applied minimum raw read count of 15 counts with significance defined as p_adj_ < 0.05 (Love et al., 2014). For K-means analysis, RNA-Seq data were analyzed using the package “coseq” with the following parameters: K= 2:25, transformation= “logclr”, norm= “DESeq”, meanFilterCutoff= 50, model= “kmeans”, iter.max= 10, seed= 12345. Heatmaps were generated with the pheatmap function using transformed normalized counts.

### Graphs and statistics

Boxplots were generated using ggplot2 (Wickham, 2016) and the Tukey method used to define outliers. Bar graphs were generated using Adobe Illustrator. A one-tailed t-test was used to determine significance.

### Cloning

Genes of interest were PCR amplified from cDNA isolated from stage 33 embryos using the primer sets listed below and subcloned into the pGEM-T Easy Vector system (Promega, A1360) for RNA probe synthesis. All constructs were validated by full plasmid sequencing.

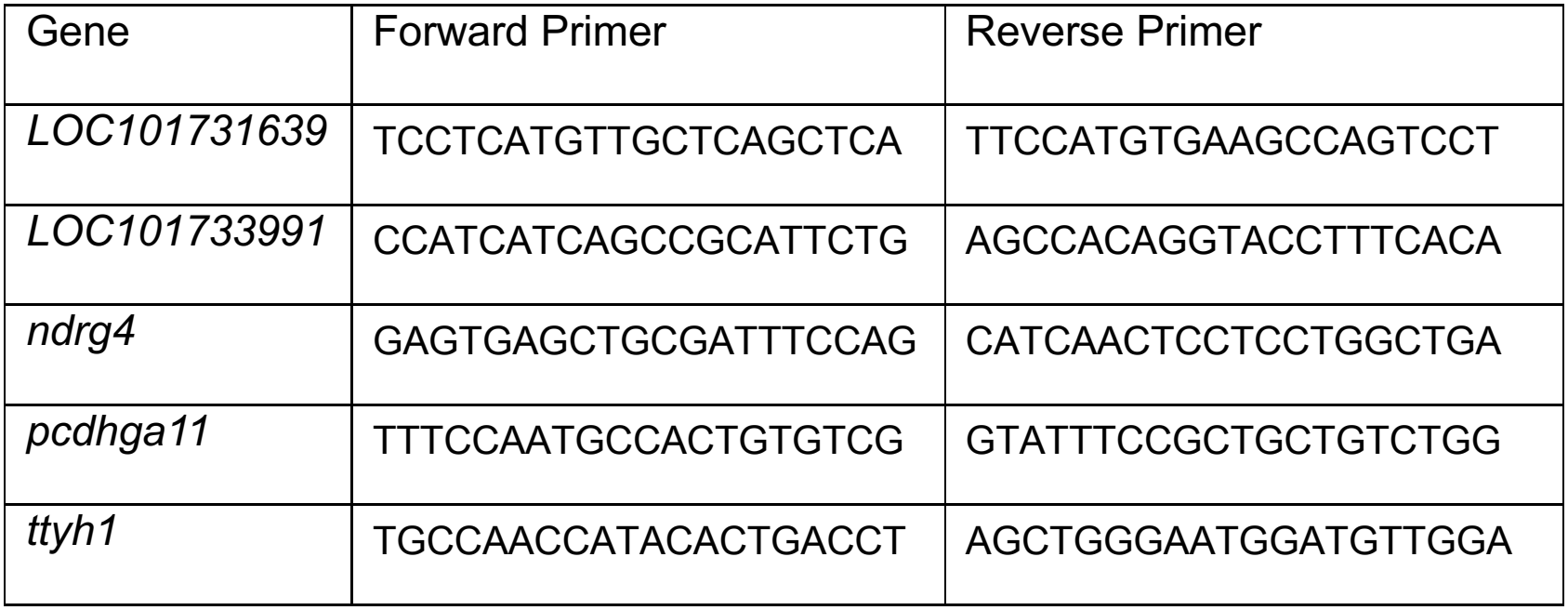

### In situ hybridization

Fixed *Xenopus* embryos or explants were rehydrated, bleached, and refixed in a 3.7% formaldehyde solution before being incubated in RNA probe overnight at 65°C. The next day, samples were washed with 2x SSC and 0.2x SSC at 65°C and then transferred to room temperature and washed in 1x MAB. Samples were incubated overnight in a 1:3000-1:4000 anti-Digoxigenin-AP (Sigma, 11093274910) solution. The next day, samples were washed with 1x MAB at room temperature. BCIP/NBT Color Development Substrates (VWR, PAS3771) were used for the color reaction. For genes where expression was not previously characterized in *Xenopus*, a sense control probe was used (data not shown) to ensure specificity of the anti-sense probe signal. All probes were synthesized using SP6, T7, or T3 RNA polymerases (Sigma, 10810274001; 10881767001; 11031163001) and DIG RNA labeling mix (Roche, 11277073910).

### CRISPR sgRNAs and microinjections

sgRNAs were designed to target exon 1 of the *ttyh1* gene (TGAGCAGTAGTCATGGGTAC and TGCTGATAGGGCCATTCCTG, GenScript). RNP complexes were warmed at 37° C for 10-15 minutes and then injected at final concentrations 250 ng/µL and 500 ng/µL for sgRNA and EnGen Spy Cas9 (NEB, Cat# MO646), respectively, with dextran 546 as tracer dye using a Nanoject III injector system (Drummond Scientific) at the 1-cell stage. Embryos were then incubated at 25-28° C for 1 hour then shifted to 22° C until collection. Membrane GFP mRNA was injected at the 1-cell stage and embryos were cultured at 22° C until embryos were used for explants experiments. Sibling embryos were used for equivalent whole mount staining.

### Measurements for wildtype and ttyh1 KO embryos

Forebrain measurements were taken at the forebrain-midbrain boundary and midbrain measurements were taken at the midbrain-hindbrain boundary. These were normalized to head width which was measured as the outer distance between the eyes. Retina width was measured from the outer edge of the visible eye (as determined by DAPI) and the lens width was measured from the edges of *crybb1* expression. These values were normalized to the measurement from the top of the brain to the tip of the cement gland (dorsal to ventral).

### Genotyping and CRISPR modification analysis

1-5 embryos (dextran-546 positive) were collected 24 hours after injection for isolation of genomic DNA using the Wizard genomic DNA isolation kit (Promega, A1125). A 650 bp fragment encompassing exon 1 of *ttyh1* was amplified with primers 5’-TGACAACACTGAGAAAGGCA-3’ (for) and 5’-TGGGAGTTGTAGTACAGAAGCA-3’ (rev) using Q5 polymerase (NEB, M0492S), purified with the Monarch PCR spin and DNA cleanup kit (NEB, T1130L), and submitted for standard Sanger sequencing to Eurofins Genomics (Louisville, KY). Received chromatograms were uploaded with sequences of *ttyh1* target sites to the ICE web analysis tool for calculating CRISPR editing efficiency (Conant et al., 2022).

### Animals

All animal procedures were approved by the Institutional Animal Care and Use Committee, University of Kentucky (IACUC #2024-4461), and are in accordance with the National Institutes of Health’s Guide for the Care and Use of Laboratory Animals.

## Acknowledgments

We thank Emily Galperin (University of Kentucky) for helpful discussions. The authors acknowledge the resources of Xenbase (https://www.xenbase.org/xenbase) and the National Xenopus Resource (https://www.mbl.edu/research/resources-research-facilities/national-xenopus-resource).

## Author Contributions

Conceptualization: ENS; Formal analysis: PBH, CTM, and ENS; Investigation: PBH, CTM, and ENS; Resources: ENS; Data curation: PBH, CTM, and ENS; Writing - original draft: ENS and PBH; Writing - review & editing: ENS, PBH, and CTM; Visualization: CTM, PBH, and ENS; Supervision: ENS; Project administration: ENS; Funding acquisition: ENS

## Data Availability

RNA-seq data has been deposited at the NCBI Gene Expression Omnibus (GEO) under the assigned accession number GSE356658.

