## Supplemental Figures for "Modeling neural plate border differentiation using a *Xenopus* organoid system"

### Supplemental Material

**Supplemental Figure 1. Comparison of *elavl3* HCR staining and HuC/D immunostaining.** Wildtype stage 37 embryos immunostained for HuC/D or probed with HCR oligos for *elavl3*. DAPI is shown in blue. *Elavl3* staining was not clearly detected in the cranial nerves, but was observed in the central nervous system.

**Supplemental Figure 2. Induction of neural crest gene expression in CHIR/BMPi treated explants.** *In situ* hybridization for *foxd3* in stage 17 untreated and CHIR/BMPi treated explants.

**Supplemental Figure 3. Hox gene expression in neural plate border explants.** Heatmap assessing expression of several *hox* genes in CHIR/BMPi treated explants.

**Supplemental Figure 4. TPM values for adenohypophyseal placode genes.** Line plots showing the average TPM and standard deviation for select adenohypophyseal in untreated and NPB explants.

**Supplemental Figure 5. K-means analysis on transcriptomes of untreated and CHIR/BMPi treated explants.** K-means clusters identified in analysis of transcriptome datasets. Cluster 10 (red box) was selected for further analysis as the expression profiled indicated genes expressed specifically in late-stage CHIR/BMPi treated explants would be enriched in that cluster.

**Supplemental Figure 6. *ttyh1* expression in wildtype embryos.** *In situ* hybridization for ttyh1 in stage 10, 17, 21, 24, and 28 embryos. Scale bars = 500 μm

**Supplemental Figure 7. CRISPR-Cas9 mediated genome editing efficiency in *ttyh1* knockout embryos.** ICE editing efficiency analysis from three biological replicates of *ttyh1* KO experiments.

**Supplemental Figure 8. Severe craniofacial cartilage phenotype in *ttyh1* knockout embryos.** Ventral and lateral images of *ttyh1* KO embryos probed with HCR oligos for *col2a1*. Arrows point to severe midline cartilage defect. Scale bars = 500 μm

**Supplemental Figure 9. Quantification of brain width changes in *ttyh1* knockout embryos.** Quantification of forebrain and midbrain widths in WT (gray) and *ttyh1* KO (blue) embryos. Forebrain: $p=0.09$; midbrain: $p(*)=0.015$.

**Supplemental Table 1. DESeq analysis for stage matched untreated and CHIR/BMPi treated explants.**

**Supplemental Table 2. List of genes in each K-means cluster.**

**Supplemental Table 3. Summary of candidate novel genes involved in cell differentiation.**

**Supplemental Table 4. List of sequences for HCR oligos.**

### Sup. Fig. 1.

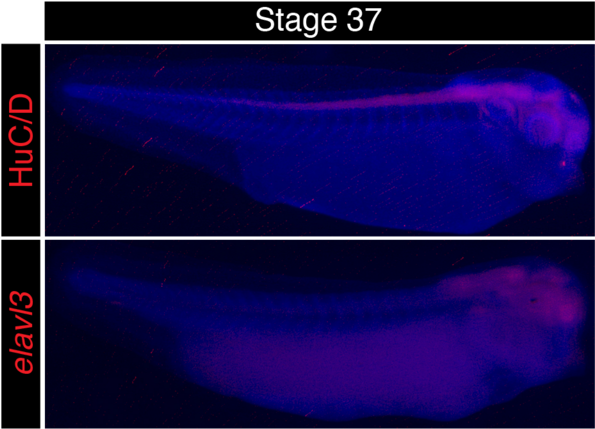

### Sup. Fig. 2.

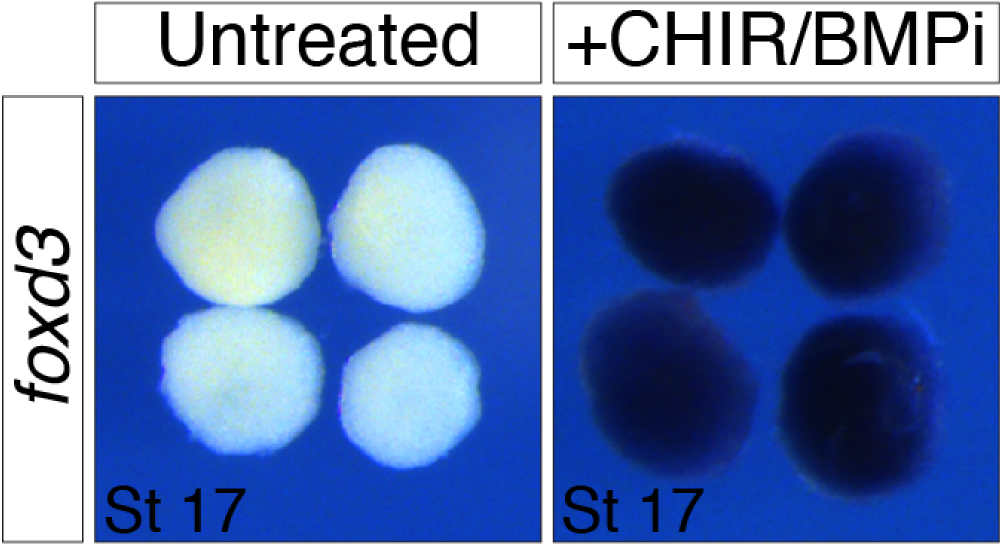

### Sup. Fig. 3.

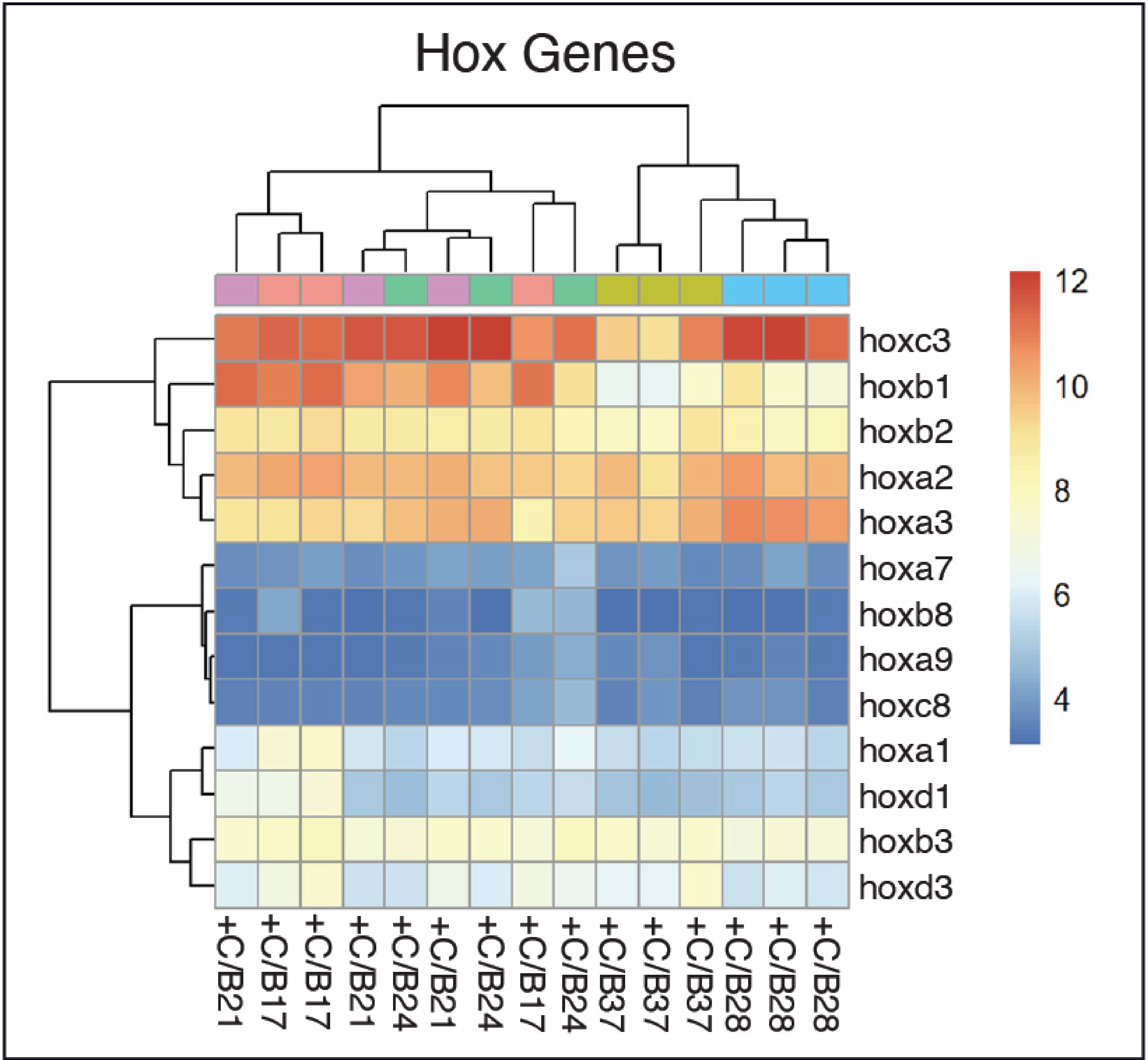


Hox Genes
12
10
8
6
4
hoxc3
hoxb1
hoxb2
hoxa2
hoxa3
hoxa7
hoxb8
hoxa9
hoxc8
hoxa1
hoxd1
hoxb3
hoxd3
+C/B21
+C/B17
+C/B17
+C/B21
+C/B24
+C/B21
+C/B24
+C/B17
+C/B24
+C/B37
+C/B37
+C/B37
+C/B28
+C/B28
+C/B28

Sup. Fig. 4.

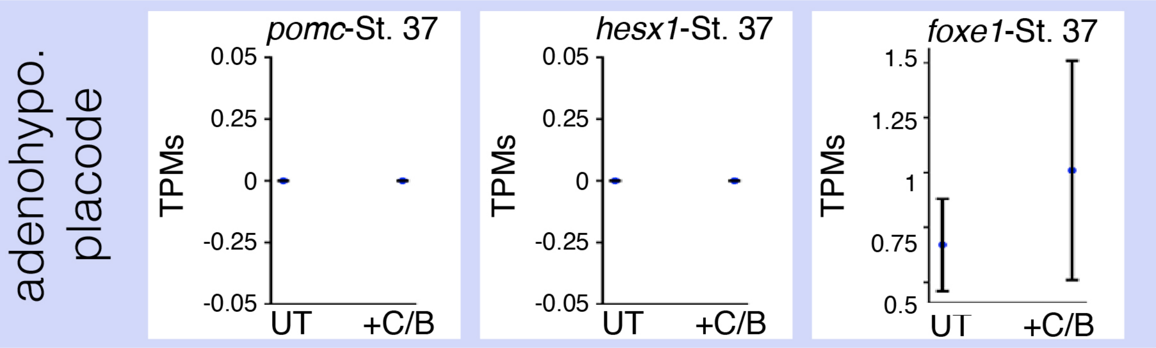

adenohypo. placode
*pomc*-St. 37
TPMs
0.05
0.25
0
-0.25
-0.05
UT
+C/B
*hesx1*-St. 37
TPMs
0.05
0.25
0
-0.25
-0.05
UT
+C/B
*foxe1*-St. 37
TPMs
1.5
1.25
1
0.75
0.5
UT
+C/B

### Sup. Fig. 5.

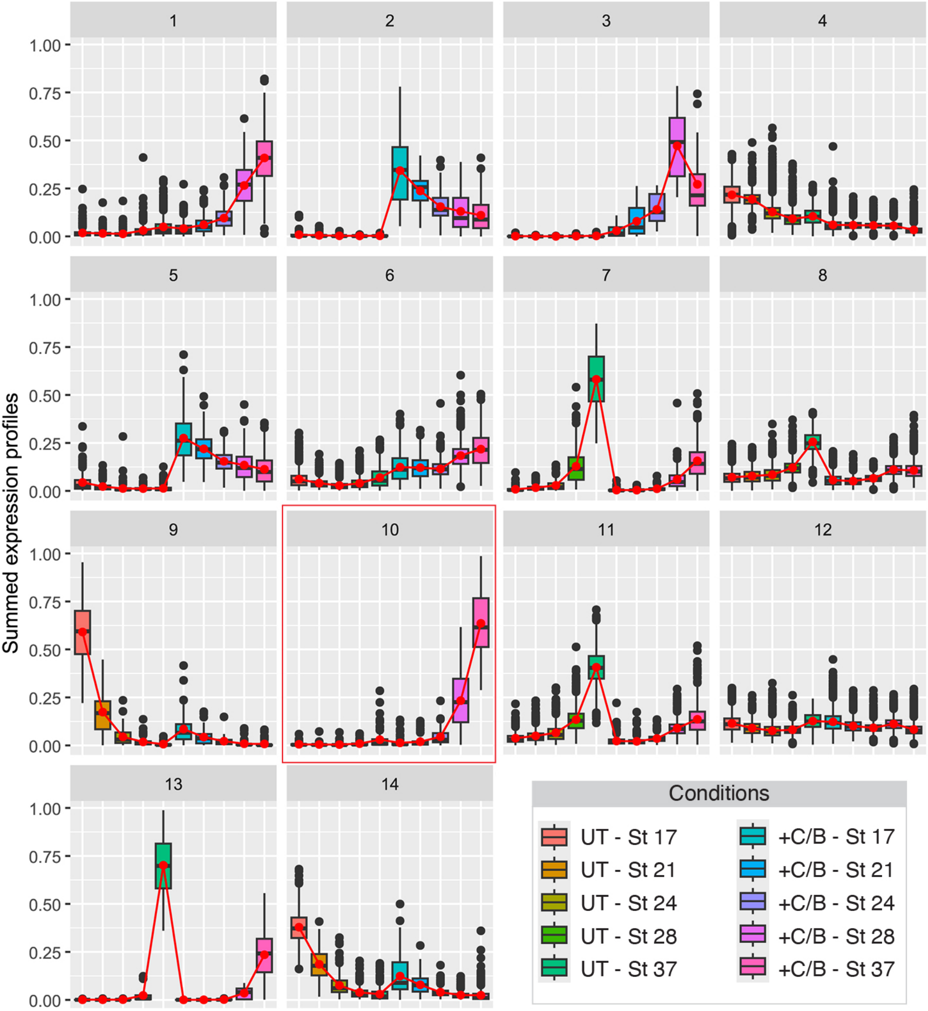

Summed expression profiles
1
2
3
4
1.00
0.75
0.50
0.25
0.00
5
6
7
8
1.00
0.75
0.50
0.25
0.00
9
10
11
12
1.00
0.75
0.50
0.25
0.00
13
14
1.00
0.75
0.50
0.25
0.00
Conditions
UT - St 17
UT - St 21
UT - St 24
UT - St 28
UT - St 37
+C/B - St 17
+C/B - St 21
+C/B - St 24
+C/B - St 28
+C/B - St 37

### Sup. Fig.6.

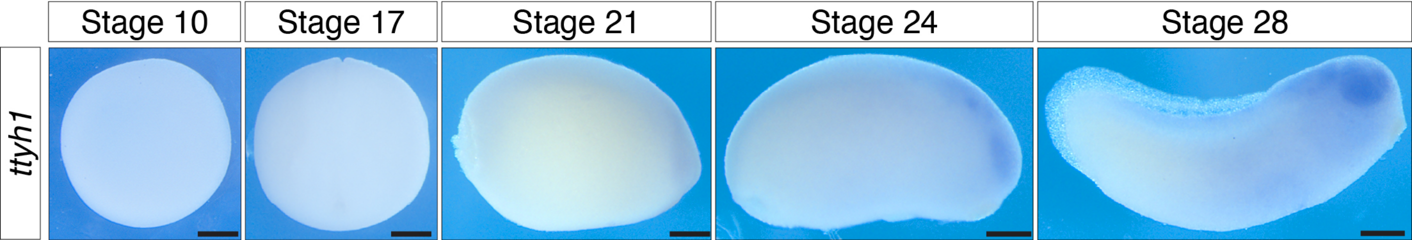

### Sup. Fig. 7.

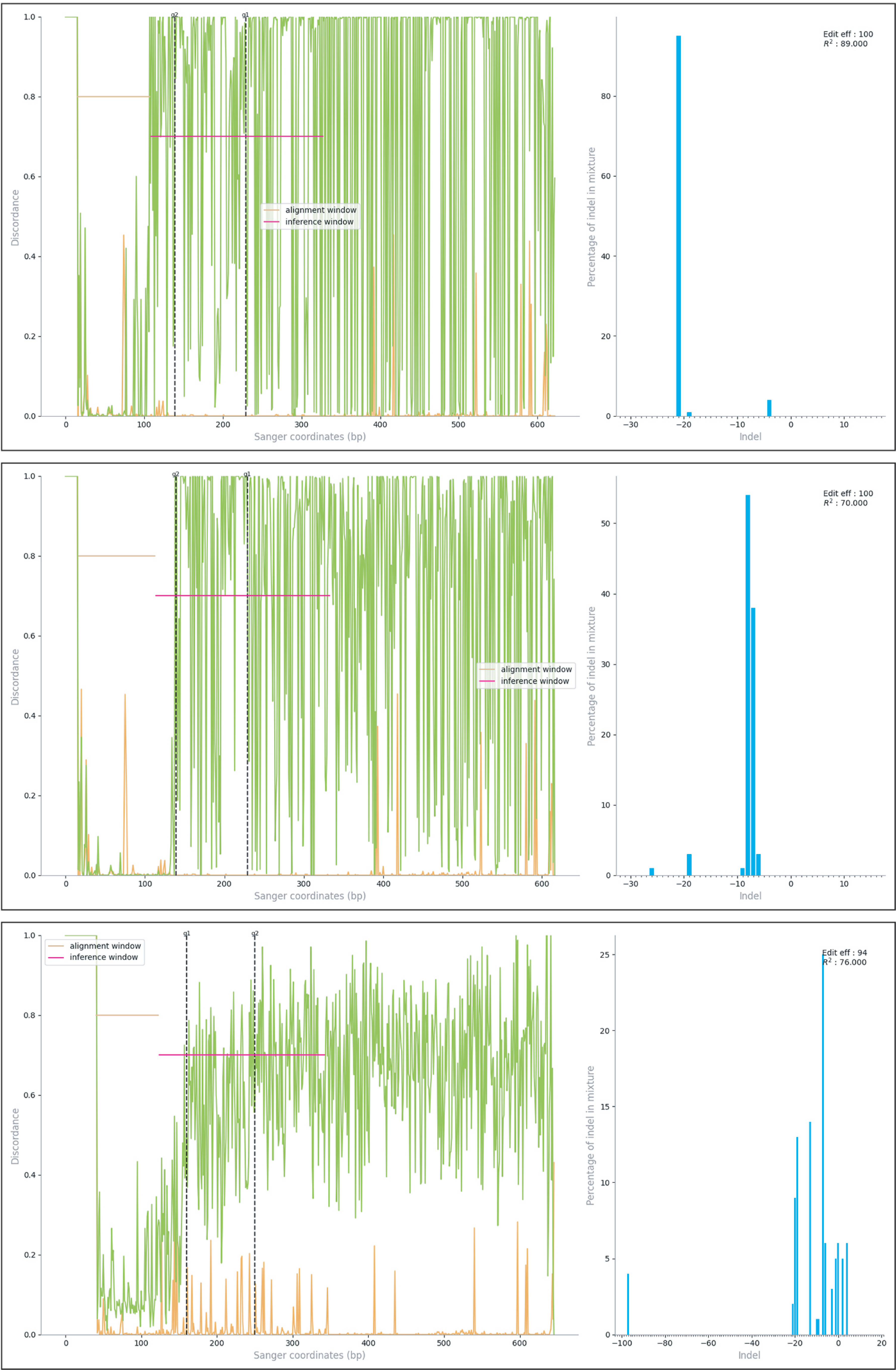


g2
g1
Discordance
1.0
0.8
0.6
0.4
0.2
0.0
0 100 200 300 400 500 600
Sanger coordinates (bp)
alignment window
inference window
Percentage of indel in mixture
80
60
40
20
0
−30 −20 −10 0 10
Indel
Edit eff : 100
$R^2$ : 89.000
g2
g1
Discordance
1.0
0.8
0.6
0.4
0.2
0.0
0 100 200 300 400 500 600
Sanger coordinates (bp)
alignment window
inference window
Percentage of indel in mixture
50
40
30
20
10
0
−30 −20 −10 0 10
Indel
Edit eff : 100
$R^2$ : 70.000
g1
g2
Discordance
1.0
0.8
0.6
0.4
0.2
0.0
0 100 200 300 400 500 600
Sanger coordinates (bp)
alignment window
inference window
Percentage of indel in mixture
25
20
15
10
5
0
−100 −80 −60 −40 −20 0 20
Indel
Edit eff : 94
$R^2$ : 76.000

### Sup. Fig. 8.

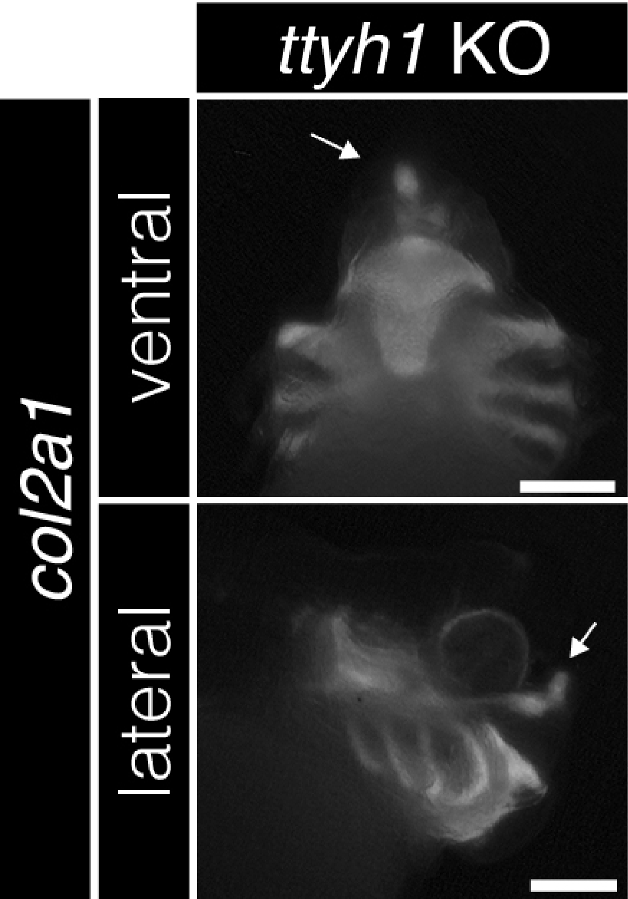

### Sup. Fig. 9.

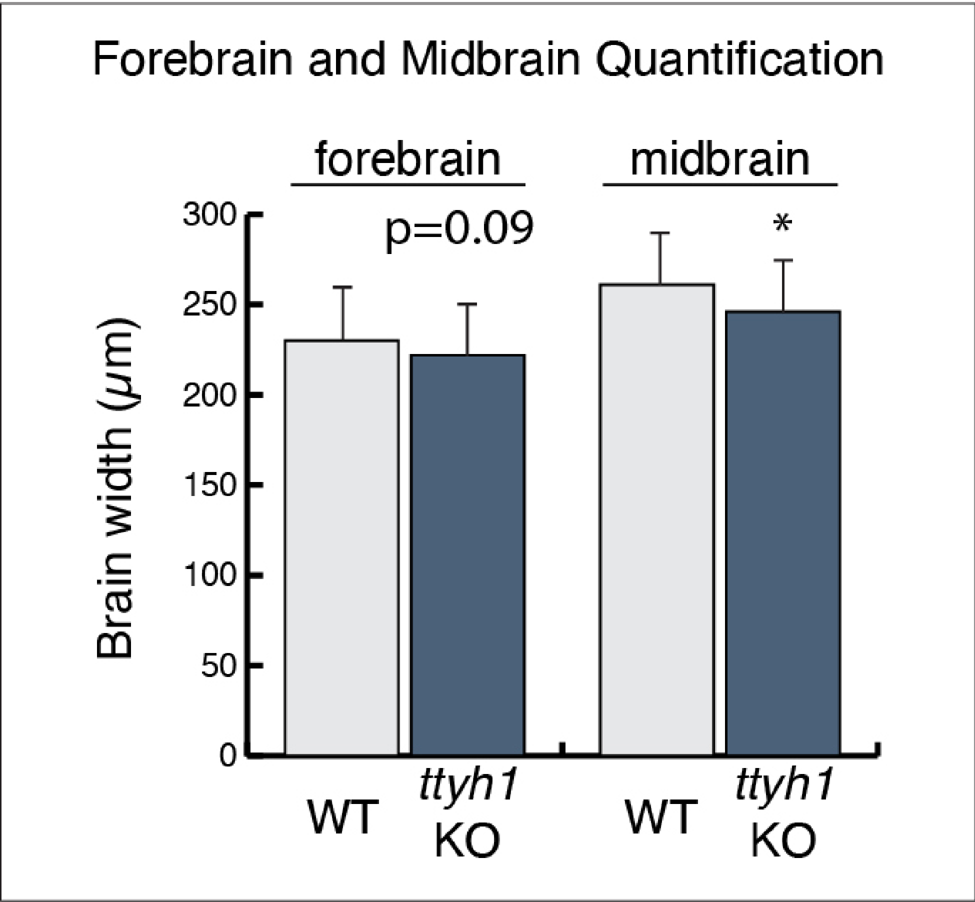

Forebrain and Midbrain Quantification
forebrain
midbrain
p=0.09
*
Brain width ($\mu$m)
300
250
200
150
100
50
0
WT
*ttyh1* KO
WT
*ttyh1* KO
